# Histology-guided modeling of anisotropic diffusion and effective signaling range in spatial transcriptomics

**DOI:** 10.64898/2026.12.18.775199

**Authors:** Jiayu Ellie Su, Tong Liu, Yongzhong Zhao, Xiaodi Wang

## Abstract

Spatial cell–cell communication (CCC) is commonly inferred from ligand–receptor expression and Euclidean proximity. However, secreted ligands diffuse through complex tissue architectures that alter the direction and extent of molecular spread. Furthermore, identifying a best-fitting spatial scale does not guarantee that the data statistically support a precise signaling range. Here, we introduce HistoRange, a computational framework that resolves both limitations by integrating registered hematoxylin and eosin (H&E) histology to define the tissue domain and parameterize a spatially varying anisotropic diffusion model for ligand transport. To our knowledge, HistoRange is the first continuum spatial CCC framework to reconstruct anisotropic transport geometry directly from histology. For each secreted ligand–receptor pair, ligand sources are propagated across the tissue over a grid of candidate length scales. A spatial association model first tests whether predicted ligand exposure correlates with receptor expression, after which a calibrated estimator determines whether the data support a bounded range interval, an upper bound, or no quantifiable range. Our transport solver agreed with analytic and independent finite-volume solutions within <1% error. Across six generative simulation models, the calibrated estimator reduced median range error from 1.00–2.38 bits to 0.50–0.75 bits. Held-out validation achieved 100% coverage for nominal 95% short-range intervals and 96.8% coverage for informative upper bounds, with zero false positives across 180 association-null tests. In synthetic H&E experiments, HistoRange accurately recovered directional transport and improved predictive accuracy when tissue anisotropy was informative. Finally, when applied to lung adenocarcinoma, HistoRange identified an effective signaling range of 53.8 µm (95% upper bound *l* < 152.2 µm) for the CXCL12–CXCR4 axis. This estimate remained robust against competing ligands and benefited directly from matched tissue histology.

**Author summary:** Cells communicate by releasing signaling molecules that travel through tissue and bind receptors on other cells. Most computational approaches use distance or nearby-cell relationships to represent this communication, but real tissue contains fibers, boundaries, gaps, and other structures that can change how signals spread. We developed HistoRange to use standard histology images as part of the transport model itself. The method reconstructs directional tissue geometry from the image, models how a ligand could spread through that geometry, and then asks whether the predicted exposure pattern matches receptor expression. Importantly, we separate detecting an association from claiming a precise signaling range, so the method can report an upper bound or decline to report a range when the data are not informative enough. Simulations showed that the transport model was numerically accurate and that the range procedure was well calibrated. In human tumor datasets, we found interaction-specific spatial scales and localized signaling patterns, including a CXCL12–CXCR4 field concentrated in immune and fibroblast-rich regions of lung adenocarcinoma. Our results suggest that tissue structure can provide useful information for interpreting spatial cell–cell signaling.

## Introduction

Multicellular tissues coordinate development, immune organization, homeostasis, and disease progression through cell–cell communication (CCC) [1]. In cancer, these interactions link malignant, stromal, immune, and endothelial cells within the tumor microenvironment and can affect angiogenesis, invasion, metastasis, and treatment response [1]. Determining which signaling interactions are spatially supported, where they occur, and over what spatial extent is therefore important for understanding tissue organization and disease. Accurate CCC inference can also help identify disease-associated signaling pathways and candidate therapeutic targets [2].

Cell–cell communication can occur through several mechanisms, including secreted signaling and direct cell–cell contact [1]. In ligand–receptor signaling, cells produce ligand molecules that bind corresponding receptors on receiving cells. Secreted ligands propagate through the surrounding tissue before reaching receptor-expressing cells, whereas contact-dependent signaling requires ligand- and receptor-bearing cells to be locally adjacent. For secreted signaling, the spatial problem is therefore not only whether source and receiver cells are close, but also how a ligand can move through the tissue between them.

Extracellular transport is shaped by tissue structure. Aligned collagen networks can produce direction-dependent macromolecular diffusion in tumors [3]; extracellular-matrix organization alters interstitial transport [4]; heparan-sulfate binding can regulate pericellular growth-factor movement [5]; and tissue topology can create diffusion barriers that reshape signaling gradients [6]. Euclidean distance alone therefore does not fully describe the relationship between a source and a receiver. Two receivers at the same distance from a ligand source can have different modeled exposures if the paths between them pass through different tissue structures.

Current spatial CCC methods incorporate tissue position through proximity, neighborhoods, graphs, optimal transport, and learned spatial relationships [7–13]. Other approaches model ligand transport more explicitly using distance-dependent diffusion, concentration decay, or competitive ligand–receptor binding [14]. Histology-aware methods use hematoxylin and eosin (H&E) morphology to improve spatial representations, expression reconstruction, or communication graphs [15–17]. However, in these approaches the geometry through which a secreted signal propagates is generally defined from coordinates, neighborhoods, graphs, or prescribed spatial functions rather than reconstructed directly from the registered tissue architecture.

Spatial signaling range has also been studied directly. SpaOTsc evaluates predictive models across candidate neighborhood distances [7]. Liu et al. use spatial ligand and receptor distributions to distinguish short- and long-range interactions, and SpaCcLink extends this idea to short-, medium-, and long-range classes [18, 19]. AMICI learns distance-dependent sender–receiver effects and derives interaction length scales from the decay of learned attention [13]. These methods establish that signaling range can itself be inferred rather than fixed in advance.

A separate statistical problem is whether a fitted scale is actually resolved by the data. Selecting the distance or scale that optimizes a predictive, likelihood, attention, or association criterion does not imply that nearby scales are distinguishable. Source geometry, spatially structured residual variation, finite tissue extent, and assay resolution can all make a range profile broad or boundary-limited. A fitted scale can therefore appear numerically precise even when the tissue contains little information that distinguishes it from nearby alternatives. Association detection and quantitative range estimation should consequently be treated as different inferential questions.

We developed HistoRange to address both problems. For secreted ligand–receptor interactions, registered H&E defines the tissue domain and a spatially varying anisotropic transport geometry. Ligand sources are propagated through this histology-defined medium over candidate effective ranges, producing modeled exposure fields at receiver locations. Contact-annotated interactions instead use a local-neighborhood exposure model and do not receive a diffusion-range parameter. Our earlier WACCCN framework introduced histology-conditioned directionality through multiscale anisotropic kernels [20]; HistoRange extends that idea to an explicit continuum transport model in which tissue architecture enters the propagation operator itself.

The second main feature of HistoRange is that it does not equate the best-fitting scale with a resolved signaling range. A covariance-aware spatial model first tests whether modeled ligand exposure predicts receptor-transcript abundance while accounting for residual spatial dependence. Detected secreted interactions then enter a separate count-based range estimator with simulation-calibrated reporting rules. The final range result can be a two-sided interval, an upper bound, or unresolved. Competing-ligand specificity, range robustness, and the predictive value of matched histology are evaluated separately rather than collapsed into one communication score.

We evaluated HistoRange through numerical verification, synthetic known-truth experiments, simulation-based calibration, and applications to multiple spatial transcriptomic datasets. Analytic solutions and an independently implemented finite-volume solver tested the transport implementation; synthetic H&E experiments tested whether directional transport geometry could be reconstructed from images; and known-range simulations tested association calibration, range recovery, and uncertainty reporting. We then applied the framework to lung adenocarcinoma, *EGFR*-mutant non-small-cell lung cancer (NSCLC), intraductal papillary mucinous neoplasm (IPMN), colorectal adenocarcinoma, and pancreatic ductal adenocarcinoma. These analyses tested both parts of the method: whether histology provided useful transport geometry and whether quantitative ranges were reported only when the observed tissue supported them.

### Cell–cell communication inference from transcriptomic and spatial data

Computational CCC inference was initially developed for dissociated single-cell transcriptomics. CellPhoneDB identifies enriched ligand–receptor interactions while accounting for multi-subunit complexes [21]; CellChat reconstructs communication networks across ligand–receptor pairs and signaling pathways [22]; and NicheNet links candidate ligands to predicted transcriptional responses in receiver cells [23]. These approaches established complementary strategies for identifying molecularly plausible communication, but dissociation removes the native spatial organization of signal sources and receivers.

Spatial transcriptomics allows communication inference to use tissue position directly. SpaTalk combines spatial proximity with ligand–receptor and downstream regulatory information [8]; COMMOT formulates spatial communication as collective optimal transport under distance constraints [9]; SpatialDM detects spatially associated ligand–receptor pairs and local interaction hotspots [10]; NCEM models effects of cellular neighborhoods on receiver gene expression using spatial graphs [11]; and Spacia models the effects of multiple spatially distributed senders on individual receivers [12]. Niche-DE uses local cellular neighborhoods to identify niche-associated expression programs, while CellNEST represents candidate communication through spatial graphs and graph neural networks [24, 25]. Although their statistical goals differ, these methods generally represent spatial organization through coordinates, neighborhoods, graphs, or pairwise distances.

Several methods also ask whether inferred communication is supported by molecular changes in the receiver. NicheNet predicts ligand-responsive target programs [23]; SpaTalk includes ligand–receptor–target regulatory relationships [8]; SPIDER evaluates spatially variable ligand–receptor interactions with support from downstream transcription factors [26]; and Renoir maps spatial ligand–target activity [27]. HistoRange uses receiver-side molecular evidence for a different purpose: receptor-transcript abundance is constructed independently of the propagated ligand field and is used to test the spatial exposure model itself. The target of inference is the geometry and effective spatial extent of modeled extracellular exposure, not a downstream ligand–target program.

### Spatial range and mechanistic ligand transport

Spatial scale enters existing CCC methods in several ways. In many approaches, the interaction distance is prescribed rather than inferred. COMMOT constrains transport using a maximum signaling distance for each ligand–receptor pair [9]. CytoSignal distinguishes contact-dependent and diffusible signaling with different spatial constructions, with diffusible signaling represented by a distance kernel over a predefined radius [28]. SCILD models ligand attenuation with distance and imposes a maximum communication distance within its transport formulation [14]. These parameters control how far signaling is allowed to act, but they are not themselves interaction-specific range estimates learned from the receiver response.

Other work treats signaling range more directly as an inferential target. Liu et al. use spatial ligand and receptor distributions with Wasserstein distances and permutation tests to classify known ligand–receptor pairs as predominantly short- or long-range [18]. SpaCcLink extends this strategy to short-, medium-, and long-range classes [19]. These methods infer a categorical spatial tendency from observed ligand and receptor distributions rather than a continuous propagation length within a physical transport model.

AMICI provides a closer precedent for quantitative range estimation. Its attention-based model learns distance-dependent sender–receiver effects and defines interaction length scales from the decay of counterfactual attention with distance [13]. HistoRange is therefore not the first spatial CCC method to estimate an interaction length scale. The difference is the quantity being estimated and how it is interpreted: AMICI learns a spatial scale of sender–receiver influence, whereas HistoRange estimates an effective range inside an explicit extracellular transport model and separately tests whether the observed tissue contains enough information to support a quantitative range statement.

Mechanistic approaches address a related limitation of proximity-based CCC. SCILD incorporates ligand diffusion, concentration decay, and competitive receptor binding in an optimization-based transport framework [14]. Daher et al. formulate tissue-scale ligand dynamics using reaction–diffusion partial differential equations and calibrate transport parameters with single-cell and spatial transcriptomic information [29]. SpaFlow and SpaGRD similarly model ligand–receptor signaling using reaction–diffusion dynamics, with SpaFlow modeling ligand production, diffusion, binding, dissociation, and degradation, and SpaGRD solving reaction–diffusion equations on spatial graphs [30, 31]. These methods establish that extracellular signaling can be modeled more mechanistically than with a fixed neighborhood or distance kernel.

The main transport distinction in HistoRange is how the propagation geometry is obtained. In the methods above, geometry is derived from coordinates, spatial graphs, or prescribed diffusion structure. HistoRange instead reconstructs the propagation medium from the registered H&E image. The tissue mask determines the continuum domain, including boundaries, holes, and disconnected components, while local image structure determines a spatially varying anisotropic diffusion tensor. Modeled ligand exposure can therefore follow aligned tissue structure and can be redirected, confined, or disconnected by the geometry of the observed section.

This difference is not equivalent to replacing Euclidean distance with a different scalar decay function. Two receivers can lie at the same Euclidean distance from a source and still have different modeled exposures because the transport paths between them pass through different tissue structures. Histology changes the propagation operator itself rather than serving only as an additional feature or a final weight on candidate communication.

A second distinction concerns what is reported as a signaling range. The scale that optimizes an objective need not be distinguishable from nearby scales in the observed tissue. HistoRange therefore separates covariance-aware association detection from post-detection range estimation and reports a quantitative range only when the fitted scale passes separate support and calibration criteria.

### Histology-aware spatial communication

Histology is increasingly integrated with spatial transcriptomics, but it can enter an analysis at different levels. Hist2Cell, SpatioCell, and DeSpaST use histological morphology to reconstruct cell identities or gene expression at finer spatial resolution [32–34]. FineST combines a histology foundation model with spatial transcriptomic measurements for nuclei-resolved expression reconstruction and ligand–receptor analysis [16]. In these approaches, histology primarily improves the molecular or cellular representation used by downstream analyses.

Histology has also been incorporated directly into CCC analysis. stLearn integrates spatial position, gene expression, and tissue morphology and uses spatially constrained testing to identify ligand–receptor interaction hotspots [15]. HARMONIC constructs ligand–receptor-specific communication graphs from spatial and molecular information and uses H&E-derived microenvironmental context to refine or filter communication edges [17]. These methods show that morphology contains information beyond transcriptomic coordinates, especially near tissue compartments and physical barriers.

HistoRange assigns registered histology a different mathematical role. Rather than using morphology primarily for expression reconstruction or discrete edge weighting, the image defines the continuum medium through which modeled extracellular signal propagates. Tissue support defines where the field can exist, local structure defines preferred directions, and image-derived anisotropy enters the diffusion tensor.

Our earlier WACCCN framework introduced histology-conditioned directional communication through orientation-sensitive multiscale wavelet features and anisotropic Gaussian kernels [20]. WACCCN allowed tissue architecture to steer modeled communication along aligned structures and restrict communication across morphological barriers, but propagation remained kernel based. HistoRange replaces that formulation with a screened anisotropic diffusion equation, giving tissue boundaries, disconnected components, local anisotropy, ligand-source configuration, and effective signaling range separate mathematical roles.

The methodological contribution of HistoRange is the combination of two features: registered histology directly defines the continuum transport geometry, and effective range is treated as a separate calibrated inferential quantity rather than automatically equated with the best-fitting scale. This makes it possible to test spatial association, quantitative range, ligand specificity, robustness, and the value of matched histology as distinct pieces of evidence.

Fig 1 summarizes the HistoRange workflow from registered histology and transcriptomic inputs through transport modeling, statistical inference, and evidence reporting.

**Fig 1.**
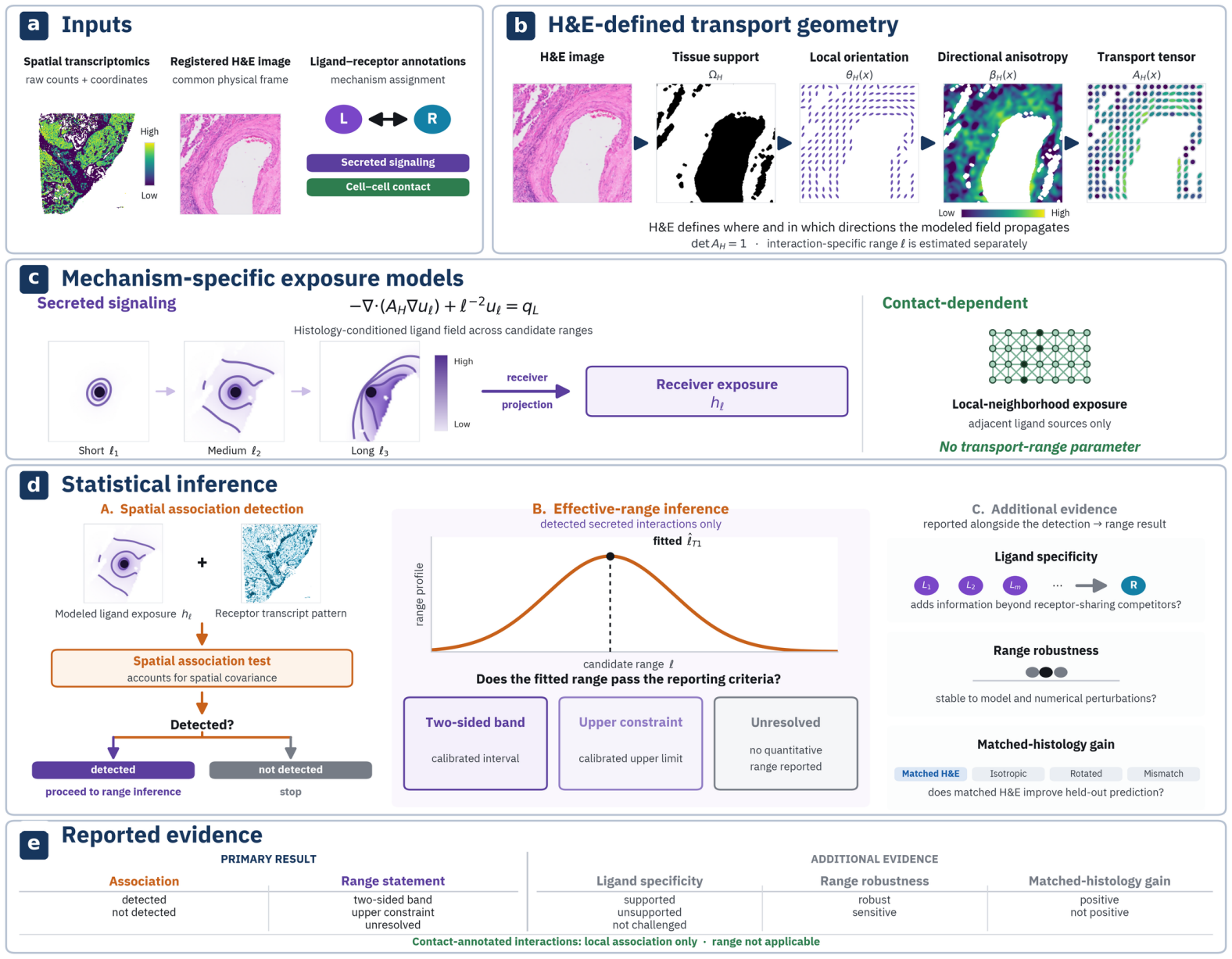
HistoRange workflow. **a**, Inputs are spatial transcriptomic counts, physical coordinates, a registered H&E image, and ligand–receptor annotations. Ligand expression defines source strength and receptor expression defines the receiver-side response. **b**, H&E is converted into a tissue-support mask and a spatially varying directional field; the resulting determinant-one tensor *A*_*H*_ (*x*) specifies relative anisotropic transport while leaving the overall signaling scale to be estimated from the molecular data. **c**, For secreted interactions, each ligand source is propagated through the H&E-defined domain by the screened anisotropic diffusion model over candidate effective ranges *l*; contact-annotated interactions instead use local-neighborhood exposure and receive no diffusion-range parameter. **d**, A covariance-aware spatial association test asks whether modeled exposure predicts receptor expression after adjustment for spatial structure. Detected secreted interactions then enter a separate count-based range estimator, receptor-sharing competitor analysis, prespecified robustness checks, and matched-versus-falsified histology comparisons. **e**, The framework reports association, quantitative range support, ligand specificity, robustness, and matched-histology contribution as distinct evidence layers rather than collapsing them into one score. The diagram distinguishes secreted transport from local contact-annotated exposure; plotted fields and decision curves illustrate the workflow rather than independent validation experiments.

## Results

We first tested the numerical transport model and the statistical range procedure using analytic, synthetic, and simulation-based benchmarks. We then applied HistoRange to lung adenocarcinoma, *EGFR*-mutant NSCLC, IPMN, colorectal adenocarcinoma, and pancreatic ductal adenocarcinoma.

### The transport solver was accurate across tested geometries

Finite-element fields closely matched exact screened-transport solutions on homogeneous no-flux domains (Fig 2). At *l/h* = 8, the maximum pointwise relative error was 0.63% and the median was 0.28%. For *l/h* ≥ 16, these values fell to 0.37% and 0.07%, respectively, with median error reaching 0.003% at *l/h* = 64. Discrete mass conservation held to 7.1 × 10^−13^ relative error, and linear-solve residuals remained below 1.7 × 10^−14^.

**Fig 2.**
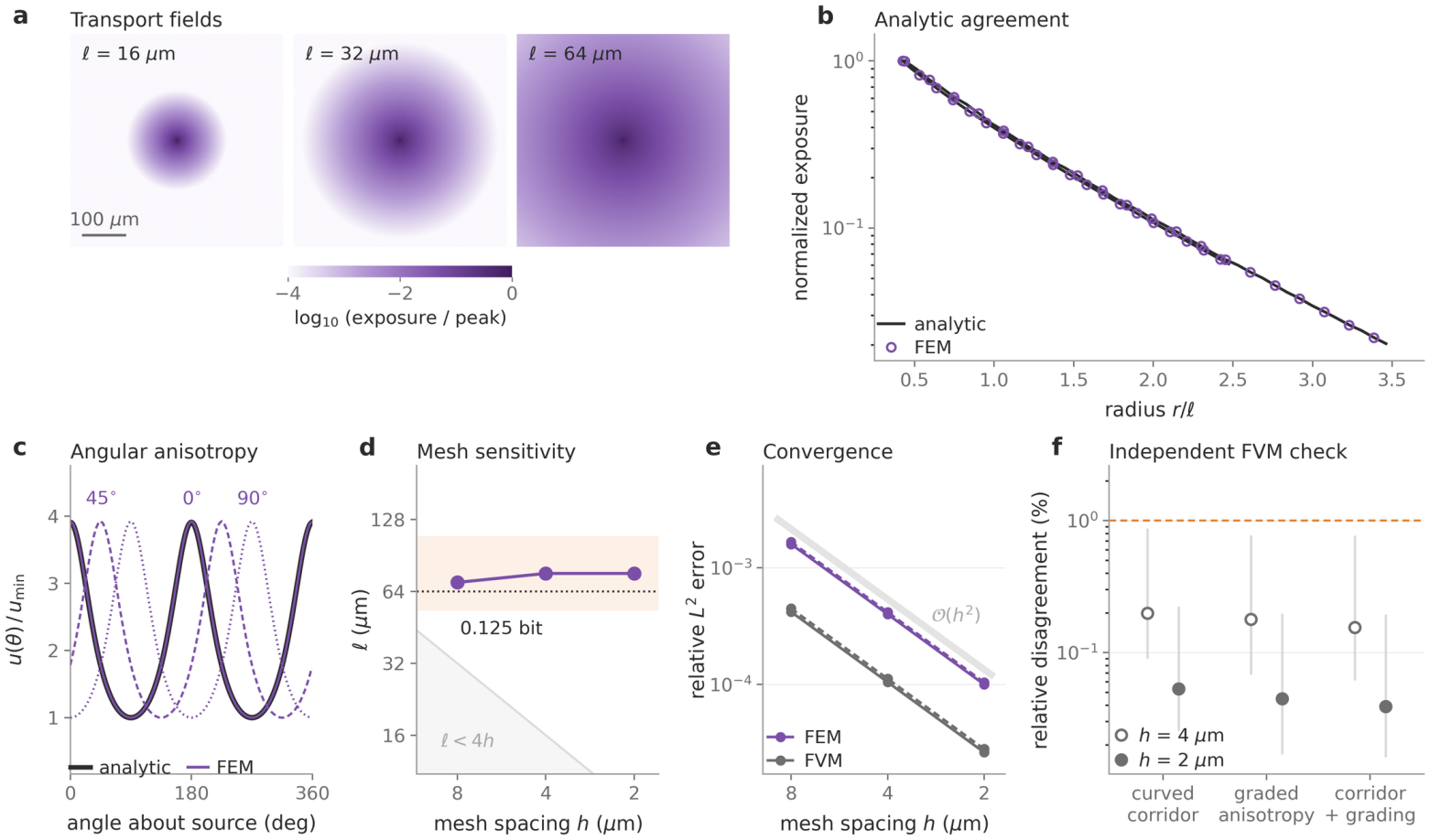
Numerical validation of the screened-transport solver. **a**, Representative finite-element exposure fields for increasing effective range *l* in a homogeneous no-flux domain; exposure is normalized to the field maximum and displayed on a logarithmic scale. **b**, Radial decay from the finite-element method (FEM) overlaid on the analytic screened-transport solution, with radius scaled by *l*. **c**, Angular exposure at fixed radius for a determinant-one anisotropic tensor with a 3:1 principal transport ratio; the numerical field reproduces the analytic directional contrast and rotates with the imposed tensor orientation. **d**, Fitted range across mesh spacings *h*; the shaded region marks *l <* 4*h*, which is excluded by the numerical-resolution rule, and the displayed shift between admissible meshes is 0.125 bit. **e**, Relative *L*^2^ error under mesh refinement for manufactured FEM and finite-volume (FVM) solutions, showing second-order convergence. **f**, Relative FEM–FVM disagreement for heterogeneous curved-corridor, graded-anisotropy, and combined geometries at *h* = 4 and 2 *µ*m; the dashed line marks 1% disagreement. The scale bar in panel a is 100 *µ*m. In panel f, open and filled markers denote the 4 and 2 *µ*m meshes, respectively.

The anisotropic solver also reproduced the imposed directionality. For a determinant-one tensor with a 3:1 principal transport ratio, angular exposure contrast at *r* = 2*l* was 3.919–3.925, compared with the analytic value 3.907 (Fig 2c). Rotating the tensor by 45° rotated the numerical field with a maximum relative deviation of 0.49%. Fitted scales were stable across the tested meshes.

For heterogeneous tensors, the independent finite-volume and finite-element solvers both showed second-order convergence. Median disagreement for curved corridors, graded anisotropy, and combined geometries was 0.16–0.20% at 4 *µ*m and 0.04–0.05% at 2 *µ*m (Fig 2e,f). Additional numerical diagnostics are given in S1 Appendix, Section S3.

### Association detection and range estimation require different models

The covariance-aware generalized least-squares (GLS) profile controlled association testing, while the separate all-bin negative-binomial range estimator, denoted T1, recovered known ranges more accurately after detection (Fig 3a–c). Across six paired generating mechanisms, T1 had lower range error in 57–82% of the 90 paired simulations, with two-sided sign-test *p* ≤ 0.026 in every mechanism. Median absolute log_2_ range error was 0.50–0.75 bits for T1, compared with 1.00–2.38 bits for the GLS profile. The largest improvement occurred under the two-part hurdle response, where median error decreased from 2.375 to 0.625 bits.

**Fig 3.**
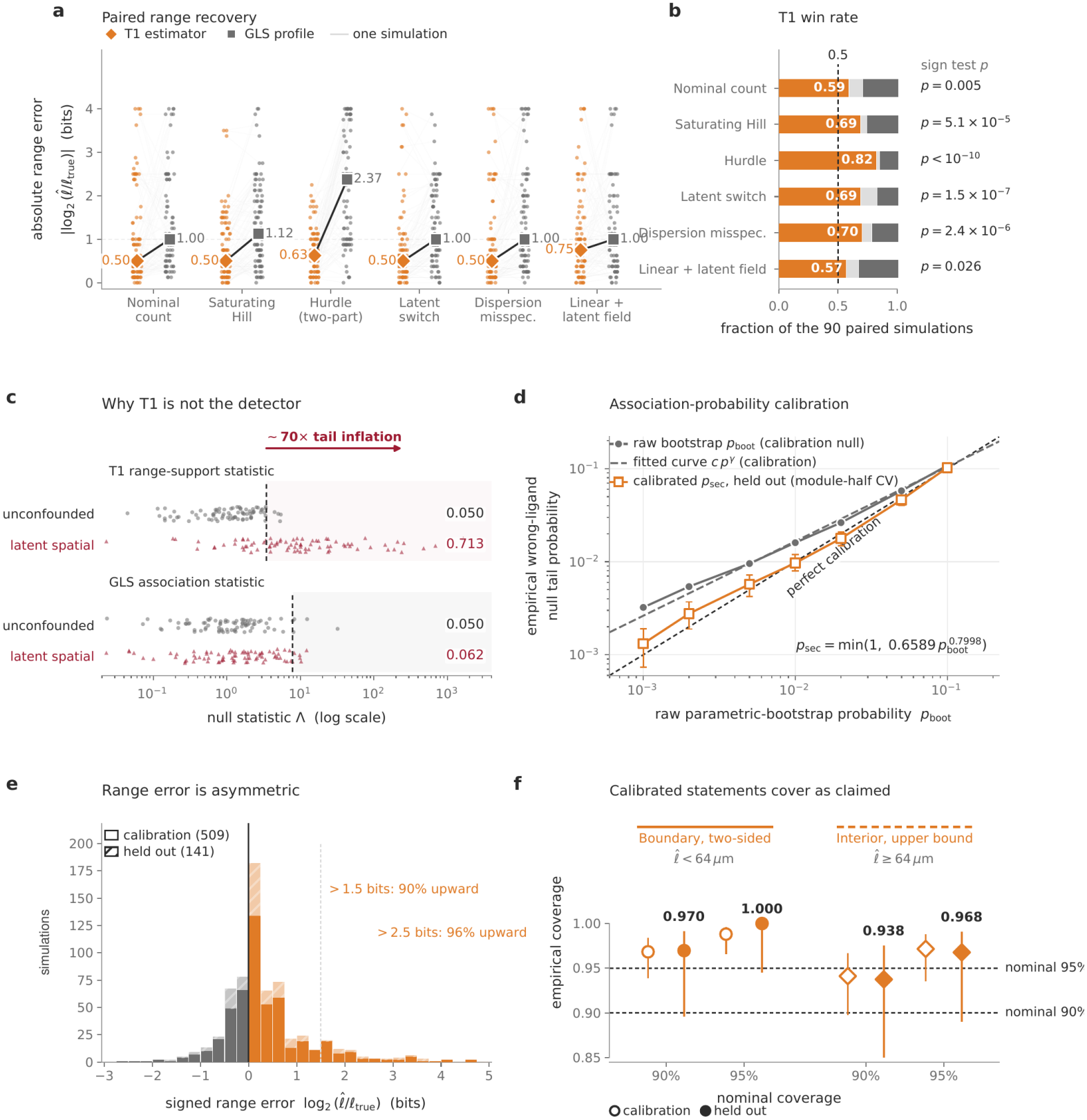
Statistical validation and range calibration. **a**, Absolute log_2_ range error for the post-detection all-bin count estimator (T1) and the covariance-aware generalized least-squares (GLS) profile in 90 paired simulations under each of six generating mechanisms: nominal count, saturating Hill, two-part hurdle, latent spatial switch, dispersion misspecification, and linear response with an added latent field. Numbers mark the median error for each estimator. **b**, Fraction of the 90 paired simulations in which T1 has lower range error than GLS; two-sided sign-test probabilities are shown at right. **c**, Null-statistic distributions under unconfounded and latent-spatial settings. T1 shows strong tail inflation and a nominal-0.05 type-I error of 0.713 under latent spatial structure, whereas the GLS detector remains near nominal behavior, motivating the separation of detection from range estimation. **d**, Empirical wrong-ligand null-tail probability versus raw parametric-bootstrap probability; the fitted power-law correction is estimated on calibration modules and evaluated on held-out modules. **e**, Signed range error for the 509 calibration and 141 disjoint held-out simulations; large errors are predominantly upward, motivating asymmetric reporting rules. **f**, Empirical coverage of the frozen 90% and 95% reporting rules for short-range two-sided statements and interior upper bounds; points show calibration and held-out coverage relative to the nominal reference lines.

Receptor-zero bins contributed substantial information about spatial extent. In the NSCLC specimen containing the quantitative chemokine results, the ratios of the presence–absence component to the positive-count component were 36 for CCL19–CCR7, 11 for CCL21–CCR7, and 206 for CCL22–CCR4, compared with a median of 2.4 across 750 evaluable modules. This explains why the all-bin model can improve range recovery after an association has been established.

The same estimator was not valid for association testing. Under an added latent spatial field, its null tail increased by about 70-fold and type-I error reached 0.71 at nominal 0.05, whereas the covariance-aware detector remained close to nominal behavior (Fig 3c). The final procedure therefore uses GLS for detection and T1 only for post-detection range estimation.

### Association probabilities and range statements were calibrated

The wrong-ligand calibration corrected residual null behavior of the secreted bootstrap and remained stable on held-out module subsets (Fig 3d). Known-range simulations showed strongly asymmetric error: 90% of errors larger than 1.5 bits and 96% of errors larger than 2.5 bits were overestimates (Fig 3e). This asymmetry motivated separate reporting rules rather than a symmetric interval around every fitted optimum.

On the disjoint held-out set, empirical coverage at nominal 95% was 1.000 for short-range two-sided intervals and 0.968 for informative upper bounds. At nominal 90%, coverage was 0.970 and 0.938, respectively (Fig 3f). The held-out association-null evaluation yielded zero false detections in 180 tests.

### H&E recovered directional transport when morphology was informative

Synthetic H&E images recovered the intended tissue-line orientation after stain separation and structure-tensor processing (Fig 4). Crossing patterns triggered isotropic fallback in 83% of receiver pixels in the displayed example, compared with 8% for single-direction texture, reducing spurious intermediate directions.

**Fig 4.**
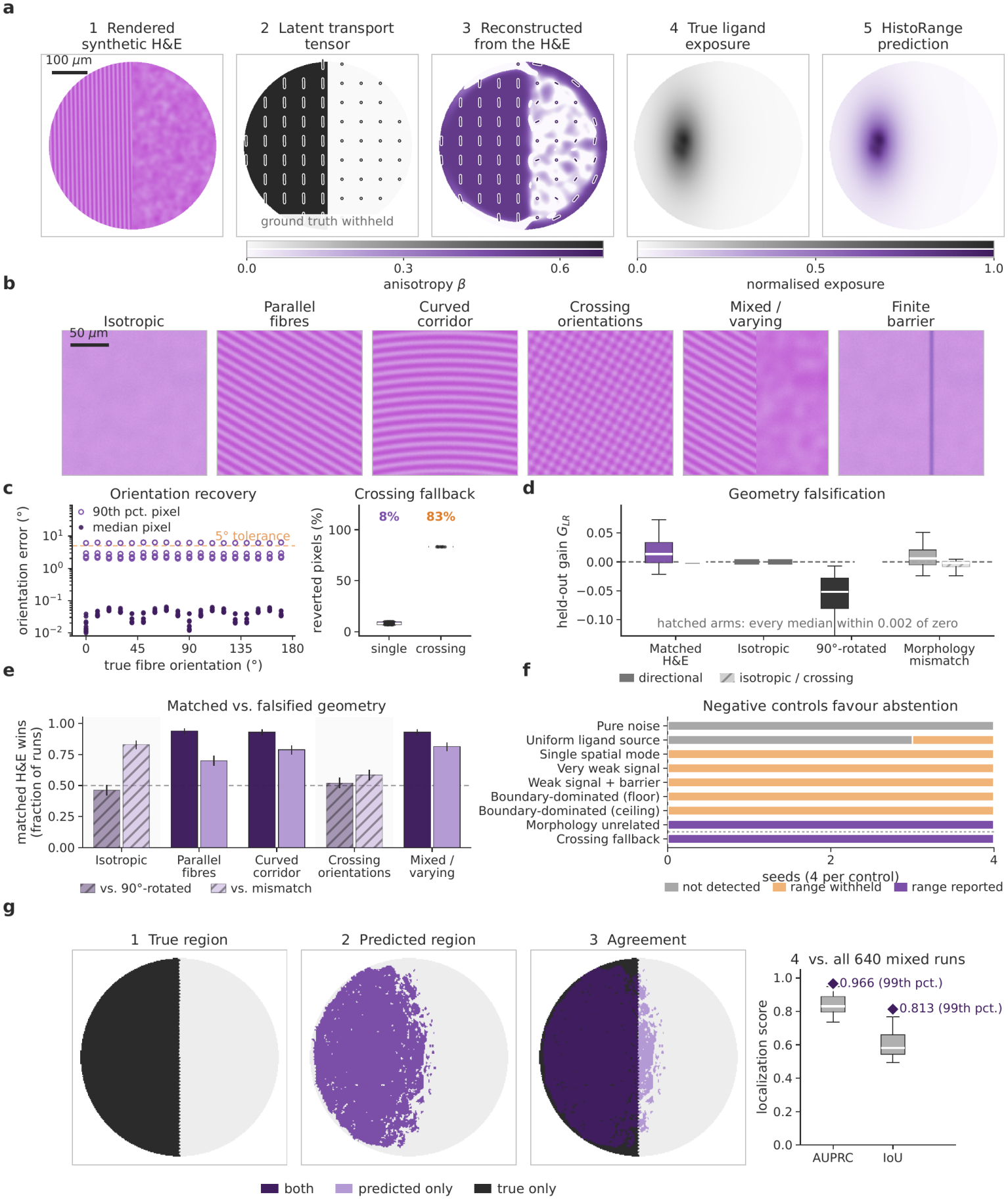
End-to-end validation of histology-derived transport geometry. **a**, Example synthetic tissue showing the rendered H&E image supplied to HistoRange, the latent transport tensor used only by the independent forward simulator, the tensor reconstructed from H&E, the true ligand-exposure field, and the HistoRange prediction. Ground-truth geometry is withheld from inference. **b**, Six morphology classes used in the benchmark: isotropic tissue, parallel fibers, curved corridors, crossing orientations, mixed or spatially varying anisotropy, and a finite barrier. **c**, Orientation-recovery error across imposed fiber angles and the crossing-orientation fallback. The displayed crossing example reverts 83% of receiver pixels to isotropic transport versus 8% for the single-direction example, reducing spurious intermediate orientations. **d**, Held-out geometry gain *G*_*LR*_ for matched H&E, isotropic, 90°-rotated, and morphology-mismatched geometries; each alternative refits its own range before held-out evaluation. Directional cases favor matched H&E, whereas isotropic or crossing cases cluster near zero. **e**, Fraction of simulations in which matched H&E outperforms the rotated or morphology-mismatched control within each morphology class. **f**, Outcomes for negative and diagnostic controls across four seeds per control, distinguishing no detection, detected association with range withheld, and quantitative range reported. **g**, Example true and predicted signaling regions for mixed tissue, their spatial agreement, and localization scores relative to all 640 mixed-geometry runs; the displayed area under the precision–recall curve (AUPRC) and intersection over union (IoU) lie at the 99th percentile. The benchmark comprised 64 parameter combinations and 10 noise realizations per geometry class (3,840 experiments across six classes). Filled and open markers in panel c show median and 90th-percentile pixel errors; the dashed line is the 5° tolerance. The scale bars in panels a and b are 100 and 50 *µ*m, respectively.

In the end-to-end simulations, the true tensor was hidden from HistoRange and used only by the independent forward solver. Matched H&E improved held-out prediction over independently refit rotated and morphology-mismatched controls in directional and mixed geometries, while isotropic and crossing cases showed little directional benefit (Fig 4d,e). Thus, the H&E-derived tensor carried useful information when directional morphology was present, but the model did not force anisotropy to help when it was absent or ambiguous.

Negative controls also behaved as intended. Pure noise was not detected, while uniform-source, single-mode, weak-signal, and boundary-dominated cases generally withheld quantitative ranges. Morphology-unrelated and crossing-fallback cases could still support a range when spatial extent remained informative (Fig 4f).

### Lung CXCL12–CXCR4 was localized and histology-dependent

The lung specimen contained 887 eligible interactions and yielded 47 detections, including 18 secreted and 29 contact-annotated associations. CXCL12–CXCR4 and PDGFB–PDGFRB remained significant in the full specimen-wide family (*q* = 0.0115 for each). AREG–EGFR had *q* = 0.0999, and GAS6–MERTK was not detected.

CXCL12–CXCR4 was examined in detail because association, range, competing-ligand specificity, robustness, matched-histology gain, and compartment localization could all be evaluated in the same interaction (Fig 5).

**Fig 5.**
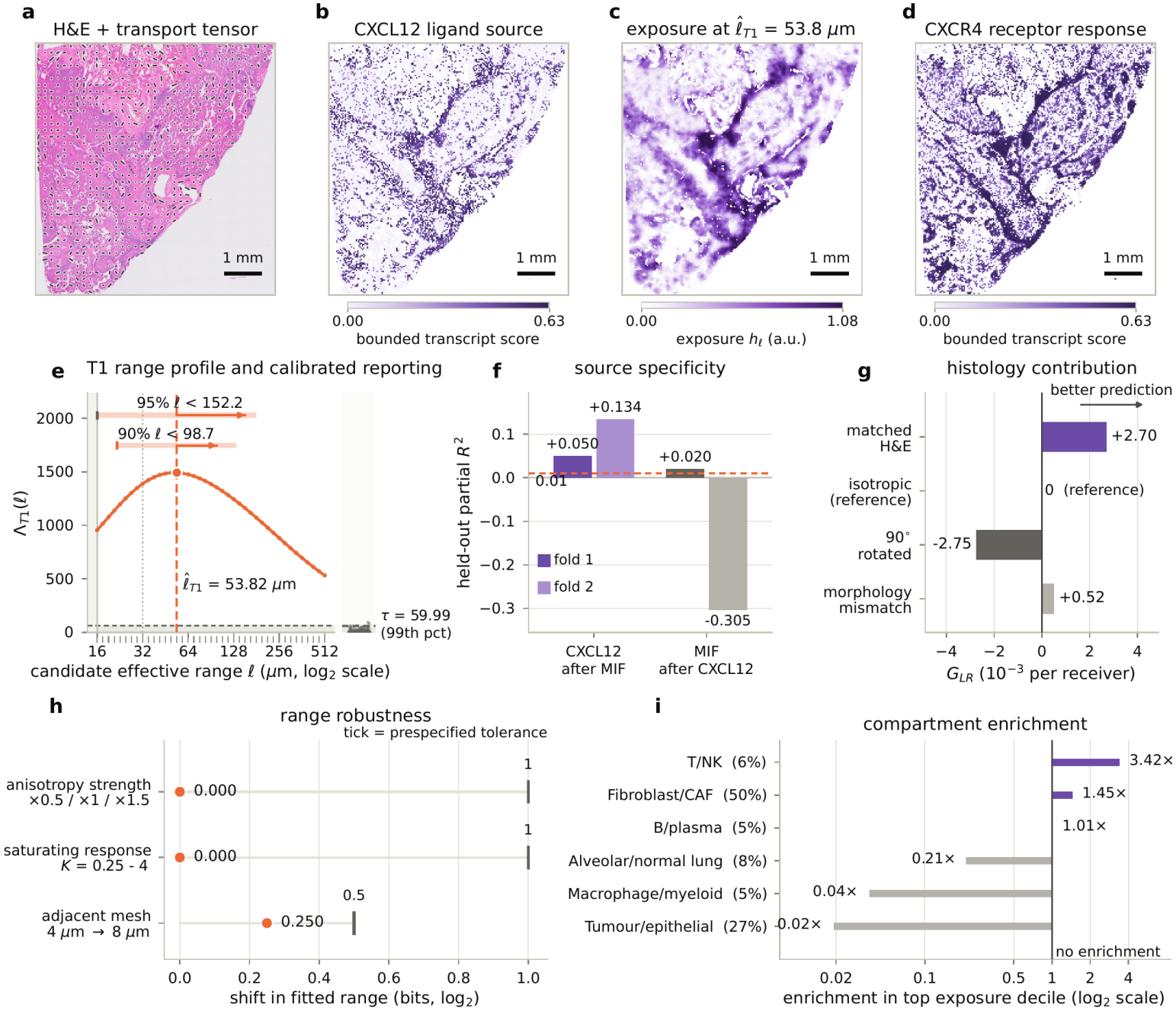
CXCL12–CXCR4 spatial organization in lung adenocarcinoma. **a**, Registered H&E section with the inferred local transport tensor over the tissue domain. **b**, Spatial distribution of the bounded CXCL12 transcript source score. **c**, Modeled CXCL12 exposure after anisotropic propagation through the matched H&E geometry at the post-detection fitted range 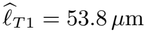. **d**, Bounded CXCR4 receptor-transcript response used for spatial association testing. **e**, T1 range-support profile over the trusted 16–512 *µ*m grid. The optimum is 53.82 *µ*m; because the two-sided interval reaches the lower trusted boundary, the primary statements are calibrated upper bounds of *l <* 98.7 *µ*m at 90% and *l <* 152.2 *µ*m at 95%. The local support threshold is *τ* = 59.99. **f**, Two-fold competing-ligand analysis for the receptor-sharing ligand MIF. CXCL12 retains positive held-out partial *R*^2^ in both folds (0.050 and 0.134), whereas MIF does not add consistent information after CXCL12. The dashed line marks the 0.01 specificity criterion. **g**, Held-out geometry contribution *G*_*LR*_ relative to isotropic transport: matched H&E improves prediction by 2.70 *×* 10^−3^ per receiver, the 90°-rotated field is worse than isotropic, and the morphology mismatch gives only a small gain. **h**, Change in fitted range under prespecified anisotropy-strength, saturating-response, and adjacent-mesh perturbations; vertical ticks mark the corresponding robustness tolerances. **i**, Compartment enrichment within the highest exposure decile, computed from the association-stage exposure field at *l* = 45.25 *µ*m among receptor-competent receivers, rather than the post-detection field in panel c. High exposure is enriched in T/NK and fibroblast/CAF regions and depleted from macrophage/myeloid and tumor/epithelial regions. T/NK denotes T cells and natural killer cells; CAF denotes cancer-associated fibroblasts. Enrichment is the compartment fraction within the high-exposure set divided by its fraction among all receptor-competent receivers; 1 denotes no enrichment. Percentages in panel i show the receiver-population composition. Scale bars in panels a–d are 1 mm.

The fitted range was 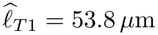 with Λ_*T* 1_ = 1492.3. Because the nominal 95% two-sided interval reached the 16 *µ*m trusted floor, the primary statement was the 95% upper bound *l <* 152.2 *µ*m; the 90% upper bound was *l <* 98.7 *µ*m. CXCL12 added held-out predictive information beyond the receptor-sharing ligand MIF in both folds, with partial *R*^2^ values of 0.0496 and 0.1342, and passed all robustness checks. Matched H&E improved held-out prediction by 2.70 × 10^−3^ loss units per receiver relative to isotropic transport; the 90°-rotated geometry was worse than isotropic. Using the association-stage fitted exposure field, the highest exposure decile was enriched 3.42-fold in T-cell/natural killer-cell (T/NK) regions and 1.45-fold in fibroblast/cancer-associated fibroblast (CAF) regions and was nearly absent from tumor epithelium.

CXCL12–CXCR4 is an established chemokine axis involved in immune trafficking and tumor-microenvironment organization [35]. The spatial pattern here is consistent with a localized stromal–immune CXCL12–CXCR4-associated field rather than a broadly distributed tumor-epithelial signal. Because the measurements are transcript based, this remains an interpretation of the modeled exposure field rather than a direct measurement of extracellular CXCL12 protein.

CCL14–ACKR1 provided a second, shorter-range lung example with a fitted scale of 20.8 *µ*m and a 95% upper bound of 58.7 *µ*m. It remained informative against 20 eligible ACKR1-sharing ligands and passed the robustness checks. ACKR1 is associated with endothelial chemokine binding, transcytosis, and presentation [36], which is consistent with a localized chemokine-handling compartment. Additional details are given in S1 Appendix, Section S3.

### Related chemokine interactions showed different ranges across NSCLC tumors

Across four independently analyzed *EGFR*-mutant NSCLC tumors, 25 interaction–tumor detections were observed: five secreted and 20 contact-annotated. CEACAM6–CEACAM6 was detected in all four tumors, CEACAM5–CEACAM6 in three, and CCL22–CCR4 in two (Fig 6a,b).

**Fig 6.**
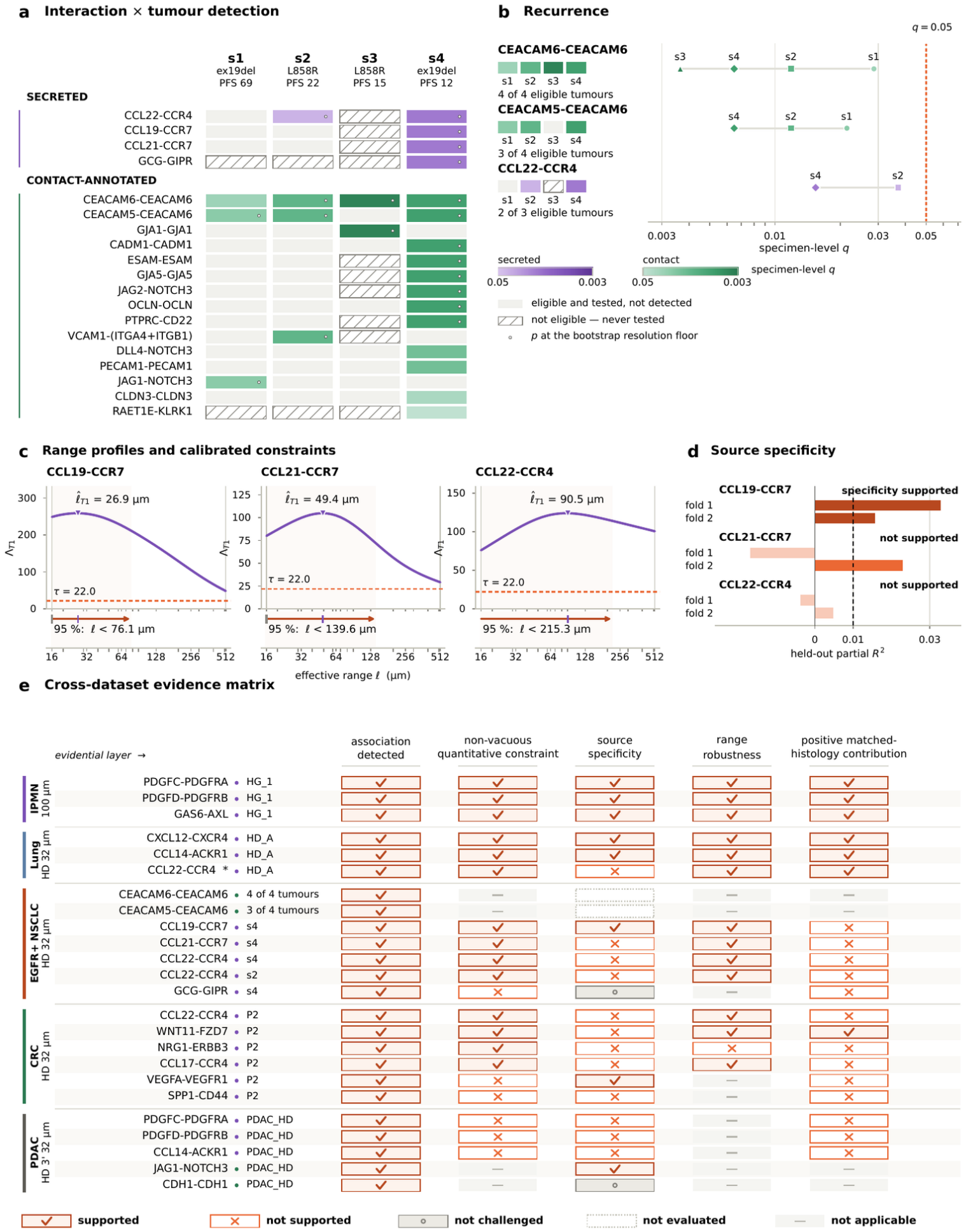
Cross-tumor recurrence and evidence across datasets. **a**, Specimen-level detections across four independently analyzed pretreatment EGFR-mutant NSCLC tumors (s1–s4), with *EGFR* genotype and progression-free survival (PFS, months) shown above each column. Rows are separated into secreted and contact-annotated interactions. Color intensity encodes the specimen-level *q* value within each mechanism class; hatched cells were not eligible and therefore were never tested, and open circles mark probabilities at the bootstrap-resolution floor. **b**, Recurrence of CEACAM6–CEACAM6, CEACAM5–CEACAM6, and CCL22–CCR4 across eligible tumors. Marker positions show specimen-level *q* values, and the vertical dashed line marks the *q* = 0.05 detection threshold. **c**, T1 range-support profiles for CCL19–CCR7, CCL21–CCR7, and CCL22–CCR4 in tumor s4. The fitted optima are 26.9, 49.4, and 90.5 *µ*m, respectively; dashed horizontal lines show the specimen-specific support threshold *τ*, and arrows below each profile show the calibrated 95% upper constraints of 76.1, 139.6, and 215.3 *µ*m. **d**, Two-fold competing-ligand specificity measured by held-out partial *R*^2^; the dashed vertical line is the prespecified 0.01 threshold that must be met or exceeded in both folds. CCL19–CCR7 passes, whereas CCL21–CCR7 and CCL22–CCR4 do not. **e**, Cross-dataset evidence matrix summarizing representative interactions from IPMN, lung adenocarcinoma, EGFR-mutant NSCLC, colorectal adenocarcinoma, and pancreatic ductal adenocarcinoma. Columns separately record association detection, a non-vacuous quantitative range constraint, source specificity, range robustness, and positive matched-histology contribution. Symbols distinguish supported, not supported, not challenged, not evaluated, and not applicable evidence layers, emphasizing that detection alone does not imply a resolved range, unique ligand source, robustness, or histology dependence. Gray cells in panel a denote eligible interactions that were tested but not detected. Secreted and contact-annotated detections use separate purple and green color scales. Contact interactions have no diffusion-range parameter; dashes in range-related columns therefore denote not applicable, not a failed range test.

Three secreted interactions in tumor s4 supported quantitative upper bounds: CCL19–CCR7, 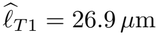 and *l <* 76.1 *µ*m at 95%; CCL21–CCR7, 49.4 *µ*m and *l <* 139.6 *µ*m; and CCL22–CCR4, 90.5 *µ*m and *l <* 215.3 *µ*m. All three were robust, but only CCL19–CCR7 passed the competing-ligand specificity test (Fig 6c,d).

CCL19 and CCL21 share CCR7 but differ in extracellular presentation and cellular context. CCL21 is more strongly associated with glycosaminoglycans and extracellular matrix, whereas CCL19 is comparatively soluble [37, 38]. Their different fitted ranges are therefore biologically plausible, but only CCL19–CCR7 was distinguishable from other CCR7-sharing ligands in this specimen. The CCL21 result is better interpreted as a CCR7-associated spatial field than as uniquely attributable to CCL21.

### Coarser IPMN data supported broader stromal ranges

Across the three IPMN sections, 640 of 975 interaction–section fits were testable and 46 were detected, comprising 37 secreted and 9 contact-annotated associations. On the published pathway-concordance benchmark, HistoRange achieved a mean F1 of 0.191. Section-level and mean F1 scores for the evaluated methods are shown in Table 1. Because the trusted grid began at 64 *µ*m, all quantitative IPMN results were one-sided.

**Table 1.** Pathway-concordance F1 scores on the three IPMN sections.

| **Method** | **LG_1** | **HG_1** | **PDAC_3** | **Mean F1** |
|---|---|---|---|---|
| **HistoRange** | 0.000 | 0.240 | 0.333 | **0.191** |
| CellPhoneDB | 0.133 | 0.242 | 0.279 | 0.218 |
| CellChat | 0.133 | 0.231 | 0.222 | 0.195 |
| COMMOT | 0.105 | 0.258 | 0.273 | 0.212 |
| SpatialDM | 0.267 | 0.222 | 0.417 | 0.302 |
| SpaTalk | 0.103 | 0.235 | 0.261 | 0.200 |
| SpaCCI | 0.108 | 0.267 | 0.255 | 0.210 |
| NicheDE | 0.182 | 0.000 | 0.323 | 0.168 |

Mean F1 is the arithmetic mean across LG\_1, HG\_1, and PDAC\_3.

In HG_1, PDGFC–PDGFRA had 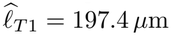 with a 95% upper bound of 469.5 *µ*m, and PDGFD–PDGFRB had 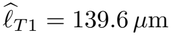 with an upper bound of 332.0 *µ*m. Both passed specificity and robustness checks. GAS6–AXL was also specific and robust at 90% coverage, while its 95% bound extended beyond the trusted ceiling and was therefore not informative.

PDGFRA is associated with fibroblastic and mesenchymal stromal populations, whereas PDGFRB is prominent in pericytes, vascular mural cells, and fibroblastic stroma [39]. PDGF-C and PDGF-D are also secreted in latent forms that require extracellular proteolytic activation [40]. The broader IPMN estimates are therefore consistent with signaling organized across multicellular stromal and vascular regions, although the coarser Visium spacing limits direct comparison with the shorter ranges seen in the higher-resolution datasets.

### Some tissues supported association without a resolved range

In colorectal adenocarcinoma, 815 interactions were testable and 63 were detected, including 23 secreted and 40 contact-annotated associations. Four secreted interactions yielded informative 95% upper bounds: CCL22–CCR4 *<* 107.6 *µ*m, WNT11–FZD7 *<* 107.6 *µ*m, NRG1–ERBB3 *<* 139.6 *µ*m, and CCL17–CCR4 *<* 152.2 *µ*m. Three of the four were robust, but none passed the competing-ligand specificity test. VEGFA–VEGFR1 showed the opposite pattern, passing the competing-ligand test without sufficient support for a quantitative range.

The colorectal associations are compatible with known tumor, stromal, and immune programs, including CCL17/CCL22–CCR4 signaling, WNT11–FZD7 in colorectal tumor-cell motility, and fibroblast-associated NRG1–ERBB3 signaling [41–43]. These literature links provide biological context but do not identify the sender and receiver cell types directly in this section. Matched anisotropic histology also showed little overall advantage over isotropic transport, while SPP1–CD44 remained localized to macrophage-rich and tumor-border regions.

In pancreatic ductal adenocarcinoma, 436 eligible tests yielded 16 detections: four secreted and 12 contact-annotated. None of the four secreted associations supported a quantitative range. Two fitted at the 16 *µ*m floor and two had interior optima below the local support threshold. No secreted interaction passed the competing-ligand test, while the contact-annotated JAG1–NOTCH3 interaction did. These results show that association-level evidence can remain informative even when the data do not support a range, unique ligand attribution, or a benefit from anisotropic histology.

Table 2 summarizes the principal informative range estimates across the biological datasets.

**Table 2.** Principal informative range estimates.

| **Interaction** | **Dataset** | **Fitted scale** | **Primary range statement** | **Specificity** | **Robust** |
|---|---|---|---|---|---|
| CXCL12–CXCR4 | Lung adeno. | 53.8 µm | 95%: ℓ < 152.2 µm | yes | yes |
| CCL14–ACKR1 | Lung adeno. | 20.8 µm | 95%: ℓ < 58.7 µm | yes | yes |
| CCL19–CCR7 | NSCLC s4 | 26.9 µm | 95%: ℓ < 76.1 µm | yes | yes |
| CCL21–CCR7 | NSCLC s4 | 49.4 µm | 95%: ℓ < 139.6 µm | no | yes |
| CCL22–CCR4 | NSCLC s4 | 90.5 µm | 95%: ℓ < 215.3 µm | no | yes |
| PDGFC–PDGFRA | IPMN HG_1 | 197.4 µm | 95%: ℓ < 469.5 µm | yes | yes |
| PDGFD–PDGFRB | IPMN HG_1 | 139.6 µm | 95%: ℓ < 332.0 µm | yes | yes |
| GAS6–AXL | IPMN HG_1 | 234.8 µm | 90%: ℓ < 469.5 µm | yes | yes |
| CCL22–CCR4 | Colorectal | 38.1 µm | 95%: ℓ < 107.6 µm | no | yes |
| WNT11–FZD7 | Colorectal | 38.1 µm | 95%: ℓ < 107.6 µm | no | yes |
| NRG1–ERBB3 | Colorectal | 49.4 µm | 95%: ℓ < 139.6 µm | no | no |
| CCL17–CCR4 | Colorectal | 53.8 µm | 95%: ℓ < 152.2 µm | no | yes |

The fitted scale and primary reported bound are shown separately from competing-ligand specificity and robustness. Lung adeno., lung adenocarcinoma; NSCLC, non-small-cell lung cancer; IPMN, intraductal papillary mucinous neoplasm. A “no specificity result indicates that the target did not meet the added-prediction criterion in both folds; it does not establish biological nonspecificity.

## Discussion

### Histology as transport geometry

The main methodological contribution of HistoRange is to place registered histology inside the transport model rather than using it only as contextual information. Tissue support determines where the modeled ligand field can exist, while local image structure determines preferred transport directions. This differs from distance-, neighborhood-, and graph-based representations because two receivers at the same Euclidean distance from a source can receive different modeled exposure when the paths between them traverse different tissue structures.

The H&E-derived tensor should be interpreted as a structural proxy for directional transport, not as a direct measurement of molecular diffusivity. In a homogeneous diffusion–removal model, the characteristic length is 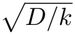; under the determinant-one normalization used here, the fitted *l* is the corresponding effective spatial scale under the tissue-defined directional metric. The normalization is important for this interpretation: histology sets relative directionality, while the interaction-specific spatial scale is estimated separately. The synthetic experiments also show that the model does not assume anisotropy is useful everywhere. Matched histology improved prediction when directional morphology was informative, but provided little advantage in isotropic or crossing-orientation settings.

The numerical tests separate this modeling question from implementation accuracy. The finite-element solver reproduced analytic and independently implemented numerical solutions with sub-percent error across the tested settings. These checks establish numerical accuracy in the tested settings; a separate biological question is whether H&E captures enough of the extracellular structure that matters for a particular ligand in a particular tissue. The matched, isotropic, rotated, and morphology-mismatched comparisons are designed to test that question directly.

### Detection is not the same as range estimation

A second contribution is the explicit separation of association detection from quantitative range estimation. The simulations showed why one model is not sufficient for both tasks. The covariance-aware GLS model controlled spatial association testing, while the all-bin T1 model recovered known ranges more accurately after detection because receptor-zero bins contained useful information about spatial extent. However, T1 was strongly anti-conservative under unmodeled spatial structure and therefore could not be used safely as the detector.

This distinction matters beyond the choice of statistical model. A best-fitting spatial scale is not automatically an identifiable biological range. Nearby scales can produce similar exposure fields, and fitted optima can be driven toward the boundaries of the usable range grid by source geometry, tissue size, or assay resolution. HistoRange therefore requires separate evidence that the range profile is informative and then attaches uncertainty using simulation-calibrated reporting rules. The result may be a two-sided interval, an upper bound, or unresolved even when the underlying association is significant.

Association detection, range support, competing-ligand specificity, robustness, and matched-histology gain consequently answer different questions. Reporting them separately avoids turning a single significant association into stronger claims about source identity, spatial extent, or transport geometry that the data may not support.

### Biological interpretation across tumor tissues

The lung adenocarcinoma analysis shows how these evidence layers can converge. CXCL12–CXCR4 is an established chemokine axis involved in immune-cell trafficking and tumor-microenvironment organization [35]. In the analyzed section, the CXCL12-derived exposure field predicted the CXCR4 transcript pattern after spatial adjustment, remained informative beyond the receptor-sharing ligand MIF, was robust to the tested perturbations, and benefited from matched H&E geometry. High modeled exposure was concentrated in T/NK and fibroblast/CAF regions rather than tumor epithelium. The resulting range bound is therefore most naturally interpreted as the supported spatial extent of a stromal–immune CXCL12–CXCR4-associated field in this section, not as a direct measurement of free CXCL12 diffusion.

CCL14–ACKR1 provided a second lung example at a shorter spatial scale. ACKR1 participates in endothelial chemokine binding, transcytosis, and presentation [36], which is consistent with a more localized chemokine-handling pattern. The contrast between the two lung examples illustrates why secreted interactions need not share a common communication radius even within the same tissue.

The *EGFR*-mutant NSCLC results further support interaction-specific organization. CCL19 and CCL21 share CCR7 but differ in extracellular presentation and matrix association [37, 38]. Their fitted ranges therefore have a plausible biological basis, but the competing-ligand test is important for interpretation: only CCL19–CCR7 was distinguishable from other receptor-sharing ligands in that specimen. The CCL21 result should therefore be treated as evidence for a CCR7-associated spatial field rather than unique attribution to CCL21.

The broader PDGFC–PDGFRA and PDGFD–PDGFRB estimates in IPMN occurred at a different assay resolution and should not be compared directly with the shorter chemokine ranges as if they measured intrinsic molecular diffusivity. PDGFRA and PDGFRB are associated with stromal and vascular cell populations, and PDGF-C and PDGF-D undergo extracellular proteolytic activation [39, 40]. The results are therefore consistent with broader growth-factor-associated organization across stromal and vascular regions, but the approximately 100 *µ*m Visium spacing limits short-range resolution.

The colorectal and pancreatic analyses are informative for a different reason. Several colorectal associations remained detectable even though the competing-ligand test or matched-anisotropy comparison was weak, and no secreted pancreatic interaction supported a quantitative range. These cases show that the evidence layers need not rise and fall together. A spatial association can be real at the transcript level without supporting a unique ligand source, a resolved range, or a measurable benefit from anisotropic histology.

### Limitations and future directions

The current model is two-dimensional and uses H&E as a structural proxy for transport geometry. In vivo ligand movement can also depend on out-of-plane structure, interstitial flow, ligand-specific binding and degradation, and interface permeability. Ligand sources and receptor responses are transcript derived rather than direct measurements of extracellular protein or receptor activation. Spatial transcriptomic count matrices are also sparse, so zero or low counts can reflect limited capture efficiency rather than true biological absence; this can affect the inferred source pattern, receptor competence, and the amount of information available for range estimation. Transcript abundance may also differ from extracellular ligand concentration, protein secretion, receptor occupancy, or downstream signaling activity. More broadly, extracellular regulation is not limited to canonical ligand–receptor pairs: tumor-secreted PRDX1, for example, can suppress T-cell receptor signaling by removing extracellular reactive oxygen species, an effect that would not be represented by ligand–receptor transcript pairs alone [44]. Accordingly, the reported associations and effective ranges should be interpreted as transcript-supported spatial signaling patterns rather than direct measurements of molecular transport or receptor activation. These limitations are especially important when interpreting the fitted *l* as an effective range rather than an intrinsic molecular diffusion constant.

Most biological analyses also contain one primary section per specimen, so larger multi-patient cohorts will be needed to evaluate the reproducibility of quantitative range estimates across individuals and tissue regions. Direct spatial protein measurements, ligand-tracing experiments, or serial-section data would provide stronger validation of the modeled exposure fields. Extensions to three-dimensional geometry, spatially varying scalar diffusivity, and explicit interface permeability could add physical specificity while retaining the current separation between transport geometry, association detection, and range support.

## Conclusion

HistoRange combines two ideas that are usually treated separately in spatial CCC analysis: tissue architecture directly defines the geometry of secreted-ligand transport, and signaling range is reported only when the data support it as a quantitative inferential target. Numerical verification, synthetic reconstruction experiments, statistical calibration, and analyses across multiple tumor datasets support both parts of the framework. By keeping association, range, ligand specificity, robustness, and matched-histology evidence separate, HistoRange provides a physically interpretable way to move beyond proximity-based communication inference without making stronger spatial claims than the observed tissue can support.

## Materials and methods

### Overview

HistoRange takes a spatial transcriptomic count matrix, observation coordinates, a registered H&E image, and ligand–receptor annotations from CellChatDB v2.1.2 [45]. Secreted interactions enter the transport model; Cell–Cell Contact interactions use a local-neighborhood model. All spatial quantities are placed in a common physical coordinate system and measured in micrometers.

The analysis separates three questions. First, does modeled ligand exposure explain receptor-transcript variation after spatial adjustment? Second, if an interaction is detected, is its spatial range sufficiently resolved to report quantitatively? Third, does the target ligand remain informative against receptor-sharing competitors, remain stable under perturbations, and benefit from the matched H&E geometry? These outputs are reported separately. Fig 1 summarizes the workflow.

Both ligand source and receptor response are transcript derived. A detected interaction is therefore a spatial association under the model, not a direct measurement of ligand protein transport or receptor activation. Likewise, a reported range is an effective spatial scale supported by the observed tissue.

### Molecular representation and eligibility

For observation *i*, let *C*_*ig*_ be the raw count of gene *g* and *s*_*i*_ = ∑_*g*_ *C*_*ig*_ the library size. Counts are converted to counts per 10,000 (CP10K) and log transformed. For a required ligand or receptor complex with subunit set *G*, the raw complex count is limited by its least abundant required subunit,

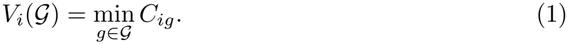

With

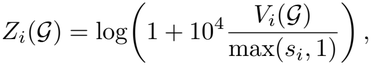

and *K*_*G*_ the median positive value of *Z*_*i*_(*G*) in the specimen, we define the bounded transcript score

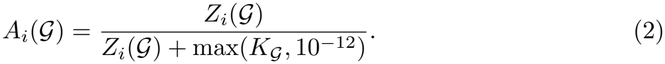

The ligand source score is *L*_*i*_ = *A*_*i*_(*G*_*L*_) and the receptor response is 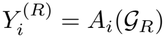. The receptor response is constructed without ligand expression, propagated exposure, candidate range, or histological geometry. Fixed quality-control and interaction-eligibility thresholds are listed in S1 Appendix and its Table A.

### H&E-derived transport geometry

The H&E image determines both where transport is allowed and which local directions are favored. Registered red–green–blue (RGB) images are converted to optical density and separated into hematoxylin and eosin channels by color deconvolution [46]. Tissue support Ω_*H*_ is constructed from optical-density evidence while retaining internal holes and disconnected components, so lumens, air spaces, and gaps can interrupt modeled transport.

Local direction is estimated from the eosin channel with a structure tensor [47]. Weak or ambiguous directional evidence is set to isotropic transport; a fourth-order circular moment is used to detect crossing patterns that would otherwise produce an artificial intermediate orientation. Full image-processing equations, thresholds, and stain vectors are given in S1 Appendix.

The resulting transport tensor is

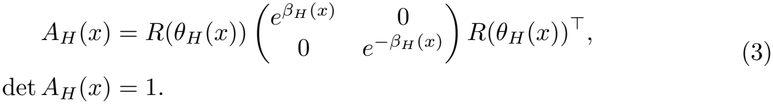

Here, *θ*_*H*_ (*x*) is the local tissue-line orientation and *β*_*H*_ (*x*) controls anisotropy strength. The determinant-one normalization lets H&E specify relative directional transport without setting the overall interaction range.

### Secreted and contact exposure models

#### Secreted transport

Because the datasets are spatial snapshots rather than time-resolved ligand measurements, secreted transport is modeled at steady state. For scalar diffusivity *D*_0_, first-order removal rate *k*, and source *s*(*x*),

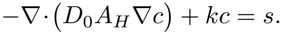

In a homogeneous medium, diffusion and removal combine into the characteristic length 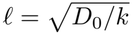. The data do not separately identify *D*_0_ and *k*, so HistoRange estimates *l* directly as the effective range under the H&E-defined geometry.

For candidate range *l*, the modeled ligand field solves

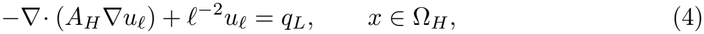

with no-flux boundary condition

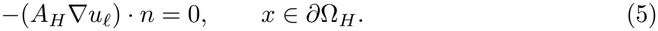

The equation is solved with triangular linear finite elements. Ligand scores are deposited over observation footprints when available, and the solved field is averaged over receiver footprints to give exposure *h*_*l*_. The default mesh spacing is *h* = 4 *µ*m, and candidate ranges must satisfy *l* ≥ 4*h*. Discretization, source deposition, and numerical checks are detailed in S1 Appendix.

Candidate ranges lie on a log_2_-uniform grid from 16 to 512 *µ*m. To avoid fitting scales that cannot be resolved by the mesh or tissue size, the trusted range is restricted to

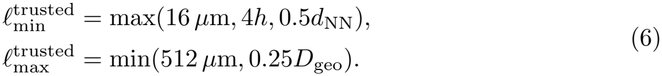

Here, *d*_NN_ is the median receiver nearest-neighbor distance and *D*_geo_ is the tissue geodesic diameter.

#### Contact exposure

Contact-annotated interactions bypass the diffusion equation. Receiver *i* is connected to sender *j* when

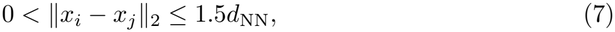

with self-links and links between disconnected tissue components excluded. After row normalization of the adjacency matrix *W*, contact exposure is *h*_contact_ = *WL*. At spot or aggregated-bin resolution this represents local assay-scale proximity, not directly observed membrane contact. Additional lattice details are given in S1 Appendix.

### Spatial association testing

For receptor-competent receivers, let *B* = [**1**, *Z*_*B*_] contain the intercept and prespecified nuisance covariates. In the lung adenocarcinoma, colorectal, pancreatic, and NSCLC analyses, *Z*_*B*_ contains receiver-state indicators and log(1 + *s*_*i*_); the IPMN benchmark uses an intercept-only baseline. Candidate covariates are centered and scaled, with rank-redundant columns omitted. A secreted interaction is modeled as

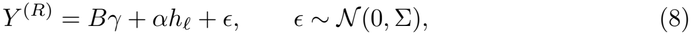

Here, residual spatial dependence is modeled with a Matérn-3/2 covariance [48],

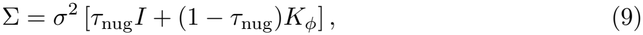

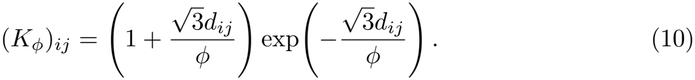

with *d*_*ij*_ = ∥*x*_*i*_ − *x*_*j*_∥_2_. The correlation length is constrained to

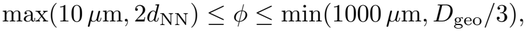

and 0.05 ≤ *τ*_nug_ ≤ 0.95. Covariance parameters are estimated by restricted maximum likelihood [49] under the baseline-only model and then held fixed while candidate ranges are compared. Full covariance is used for at most 2,000 receivers; larger sets use a deterministic nearest-neighbor Gaussian-process approximation with 30 conditioning neighbors under a maximin ordering [50]. The ordering and conditioning sets depend only on the receiver coordinates and are reused throughout covariance fitting. During cross-fitting, covariance parameters are estimated from the training fold only.

At each candidate range, generalized least squares gives the spatially weighted loss

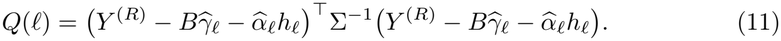

If *Q*_0_ is the baseline-only loss, the secreted association statistic is

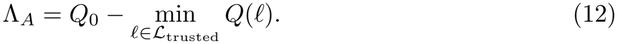

Thus, Λ_*A*_ is the largest spatially adjusted improvement obtained by adding a candidate ligand-exposure field. Contact interactions use the same comparison for their single local exposure field.

Significance is obtained by a spatial parametric bootstrap from the fitted baseline covariance model. Each secreted bootstrap replicate repeats the full search over candidate ranges, so the null distribution already includes the optimization over *l*. Final analyses use 9,999 bootstrap draws with the standard +1 Monte Carlo correction [51]. The empirical bootstrap tail for secreted interactions is then calibrated against geometry-preserving wrong-ligand nulls,

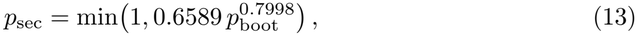

The wrong-ligand calibration preserves the observed receptor measurements, tissue geometry, and spatial sampling while substituting unrelated ligand-source fields from the same specimen. Its fitted coefficients are fixed before application to the reported biological data. Contact interactions use the uncalibrated bootstrap probability, *p*_contact_ = *p*_boot_. Secreted and contact probabilities are combined into one specimen-level testing family, and Benjamini–Hochberg false-discovery-rate correction is applied once across all eligible interactions [52], with detection at *q* ≤ 0.05.

### Post-detection range estimation

Detected secreted interactions enter a second, all-bin count model for range estimation, which we denote T1. Unlike the detector, T1 uses all in-support bins, including receptor-zero bins, because the spatial absence of receptor counts can help distinguish narrow from broad exposure fields. Let 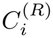 be the raw receptor or receptor-complex count. At candidate range *l*,

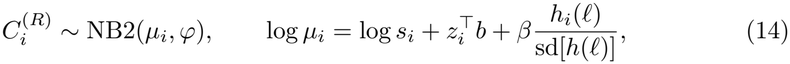

Here, NB2 has variance 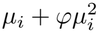. Dispersion *φ* is estimated under the no-exposure model and held fixed across the range profile. The fitted range is

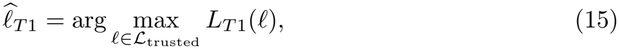

with support statistic

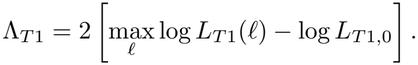

This model is not used for association detection because it does not model residual spatial covariance.

A quantitative range is reported only if 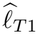 lies strictly inside the trusted grid and Λ_*T* 1_ exceeds a specimen-specific threshold *τ*_*T* 1_. The threshold is the 99th percentile of Λ_*T* 1_ among near-null secreted modules from the same specimen. Otherwise, the association remains detected but its range is reported as unresolved.

Uncertainty is calibrated from known-range simulations on the log_2_ scale. The fixed reporting constants are summarized in Table 3.

**Table 3.**
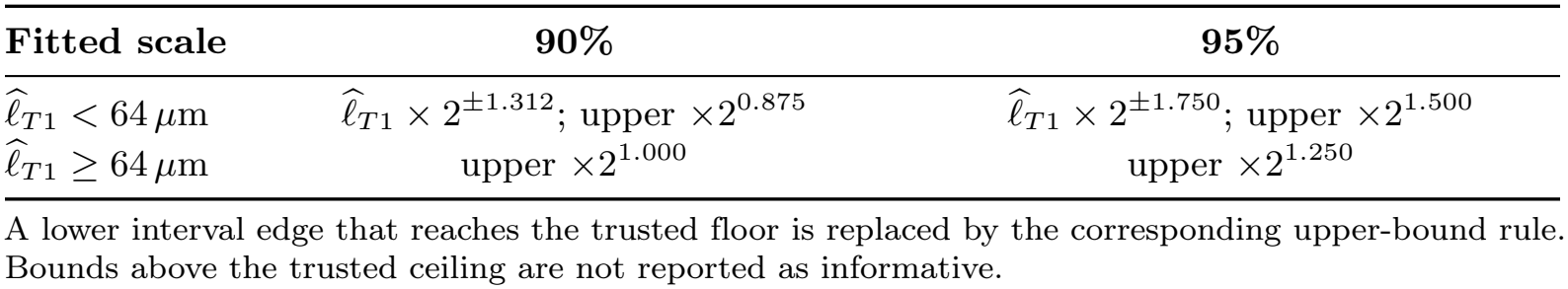
Calibrated range-reporting rules.

| **Fitted scale** | **90%** | **95%** |
|---|---|---|
| ℓ̂<sub>*T*1</sub> < 64 *μ*m | ℓ̂<sub>*T*1</sub> × 2<sup>±1.312</sup>; upper ×2<sup>0.875</sup> | ℓ̂<sub>*T*1</sub> × 2<sup>±1.750</sup>; upper ×2<sup>1.500</sup> |
| ℓ̂<sub>*T*1</sub> ≥ 64 *μ*m | upper ×2<sup>1.000</sup> | upper ×2<sup>1.250</sup> |

A lower interval edge that reaches the trusted floor is replaced by the corresponding upper-bound rule. Bounds above the trusted ceiling are not reported as informative.

The 64 *µ*m split is an empirical calibration boundary, not a biological division between signaling mechanisms. Calibration design and held-out coverage are described under Statistical benchmarks below and in S1 Appendix.

### Specificity, robustness, and matched-histology tests

#### Competing-ligand specificity

For target interaction (*L, R*), competitors are other eligible ligands linked to the same receptor or required receptor complex. Receivers are split into two checkerboard folds by an 8 × 8 equal-width partition of the observed coordinate bounding box, with fold membership given by the parity of the two block indices. Each fold serves once as the training set and once as the held-out set. With competitor exposure matrix *H*_*C*_, the target ligand’s added held-out value is

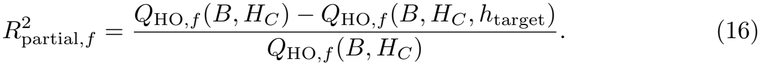

Specificity is supported when 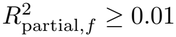 in both folds. Failure does not prove that the ligand is nonspecific; it means that added predictive information beyond the tested competitors was not supported.

#### Range robustness

Supported ranges are challenged by changing anisotropy strength, replacing the linear exposure term with a saturating response, and changing to the adjacent admissible mesh resolution. A range passes when the fitted span is at most one bit for the first two perturbation classes and the mesh change is at most 0.5 bit. Exact perturbation grids are listed in S1 Appendix and its Table A.

#### Matched histology

To test whether the registered H&E contributes useful geometry, the matched tensor is compared with three alternatives: isotropic transport, a 90°-rotated orientation field, and a within-tissue morphology mismatch obtained by block-permuting local orientation and anisotropy strength while retaining tissue support. Each geometry independently fits its range on the training fold and is evaluated on held-out receivers. The matched-versus-isotropic gain is

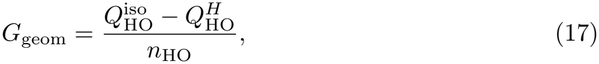

Here, positive values favor matched H&E. Association, range, specificity, robustness, and matched-histology evidence are retained as separate outputs.

### Benchmark design and biological datasets

#### Overview

The benchmarks tested four questions: whether the transport solver is numerically correct, whether the post-detection estimator recovers known ranges, whether association and range reporting are calibrated, and whether H&E can recover useful directional transport geometry. These tests were separated so that numerical accuracy, statistical calibration, and the contribution of histology can be evaluated independently.

The biological datasets then tested the full workflow across resolutions and tissue types. Table 4 summarizes their roles.

**Table 4.**
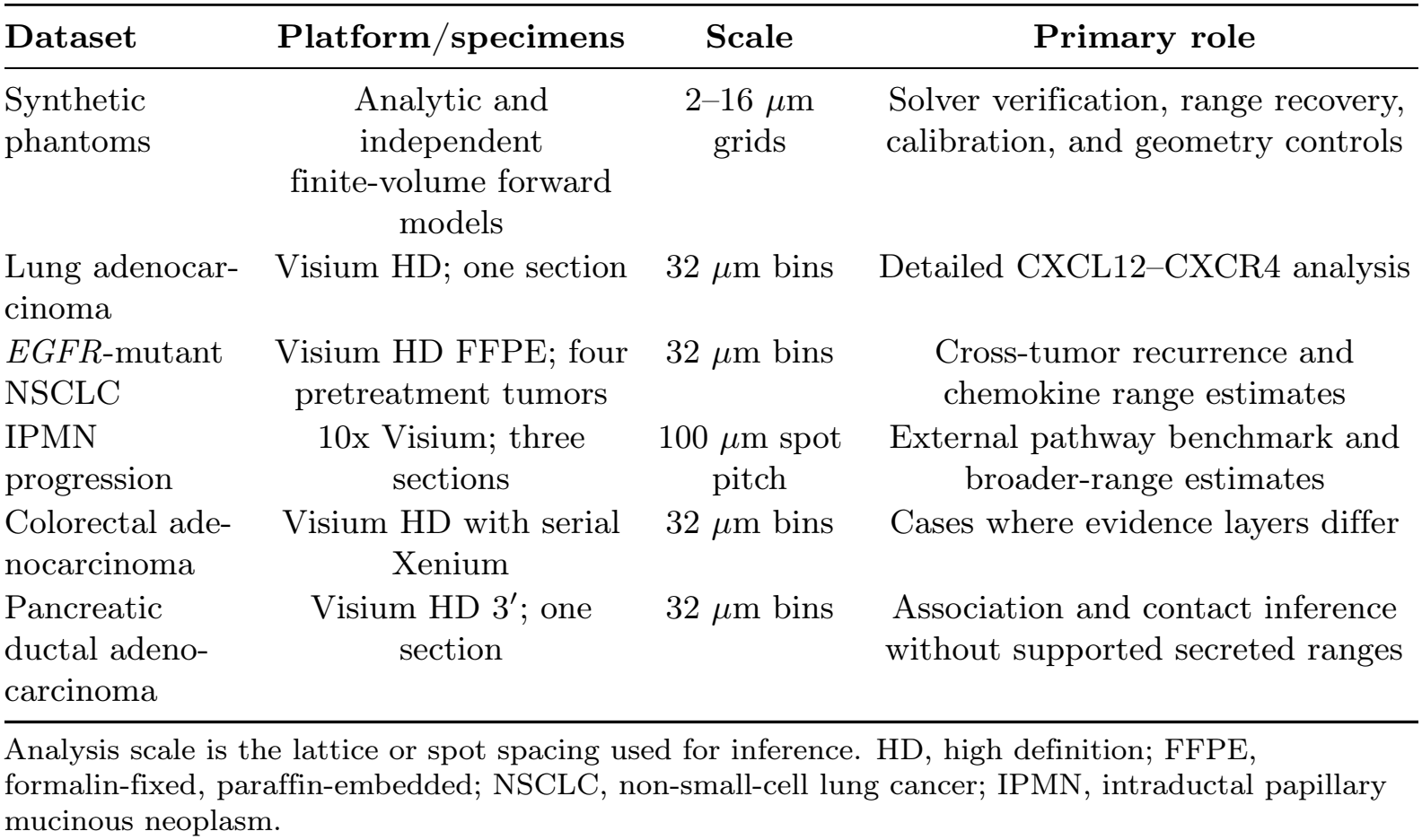
Datasets used to evaluate HistoRange.

| **Dataset** | **Platform/specimens** | **Scale** | **Primary role** |
|---|---|---|---|
| Synthetic phantoms | Analytic and independent finite-volume forward models | 2–16 µm grids | Solver verification, range recovery, calibration, and geometry controls |
| Lung adenocar-cinoma | Visium HD; one section | 32 µm bins | Detailed CXCL12–CXCR4 analysis |
| *EGFR*-mutant NSCLC | Visium HD FFPE; four pretreatment tumors | 32 µm bins | Cross-tumor recurrence and chemokine range estimates |
| IPMN progression | 10x Visium; three sections | 100 µm spot pitch | External pathway benchmark and broader-range estimates |
| Colorectal ade-nocarcinoma | Visium HD with serial Xenium | 32 µm bins | Cases where evidence layers differ |
| Pancreatic ductal adeno-carcinoma | Visium HD 3′; one section | 32 µm bins | Association and contact inference without supported secreted ranges |

Analysis scale is the lattice or spot spacing used for inference. HD, high definition; FFPE, formalin-fixed, paraffin-embedded; NSCLC, non-small-cell lung cancer; IPMN, intraductal papillary mucinous neoplasm.

#### Numerical verification

The finite-element solver was tested independently of biological inference. On homogeneous no-flux domains, numerical fields were compared with exact screened-transport solutions for isotropic and anisotropic tensors. On heterogeneous tensors without closed-form solutions, the implementation was compared with an independently written cell-centered finite-volume solver. Mesh refinement, rotational consistency, mass conservation, and boundary behavior were also checked. Numerical error was evaluated as a function of *l/h* because the smallest resolvable transport scales are limited by mesh spacing. Full test geometries and tolerances are given in S1 Appendix, Section S2.

#### Statistical benchmarks: range estimator comparison

The covariance-aware GLS profile and the all-bin count estimator were compared on paired simulations using the same receptor counts and candidate exposure fields. Six generating mechanisms were used: the nominal count model, a saturating Hill response, a two-part hurdle response, a latent spatial switch, mean-dependent count-dispersion misspecification, and a linear response with an additional latent spatial field. Each mechanism contributed 90 paired simulations. Range error is

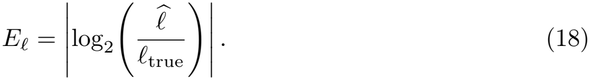

The all-bin estimator was also tested under spatially correlated null models to determine whether better range recovery would translate into valid association testing.

#### Statistical benchmarks: range and association calibration

Range uncertainty was calibrated with simulations embedded in observed tissue geometries. These simulations retained real tissue masks, H&E-derived tensors, ligand-source configurations, sequencing depths, receiver-state covariates, and fitted count dispersions while generating receptor counts at known ranges. Generating ranges were 16, 22.6, 32, 90.5, and 256 *µ*m. Reporting widths were calibrated on 509 simulations from 31 ligand–receptor modules across four specimens, then frozen and evaluated without modification on a disjoint validation set of 141 simulations from 12 modules. The support threshold *τ*_*T* 1_ was computed separately within each specimen from near-null secreted modules.

Secreted association probabilities were calibrated with wrong-ligand nulls that preserved tissue geometry, receptor measurements, and spatial sampling while replacing the target ligand field with unrelated ligand fields from the same specimen. The fitted power-law calibration in Eq. 13 was estimated from log tail probabilities over nominal probabilities from 0.10 to 0.001, with fitting and evaluation separated at the ligand–receptor module level. Exact simulation mechanisms and split details are given in S1 Appendix, Section S2.

#### Synthetic H&E benchmark

Synthetic tissues tested whether the transport geometry can be reconstructed from an image rather than supplied directly to the model. The benchmark included isotropic tissue, parallel fibers, curved corridors, crossing orientations, spatially varying anisotropy, and finite barriers. A latent tensor was used only by an independent finite-volume forward solver. received the rendered RGB H&E image and reconstructed the geometry through the same pipeline used for biological tissue.

A scrambled Sobol design [53, 54] generated 64 parameter combinations per geometry class with 10 noise realizations each, for 3,840 experiments. Matched H&E was compared with isotropic, 90°-rotated, and morphology-mismatched geometries, each with its own range fit. Endpoints included range error, held-out prediction, localization, uncertainty coverage, and failure to report a range when information is insufficient. Full parameter ranges and negative controls are listed in S1 Appendix, Section S2.

#### Lung adenocarcinoma and *EGFR*-mutant NSCLC

The lung adenocarcinoma analysis used a public 10x Genomics Visium HD section aggregated from native 2 *µ*m features to 32 *µ*m bins. A 4 *µ*m transport mesh provided the full 16–512 *µ*m candidate grid, with an 8 *µ*m mesh used for sensitivity analysis. All 887 eligible interactions entered the specimen-wide testing family. Four pretreatment *EGFR*-mutant NSCLC tumors were analyzed independently at the same 32 *µ*m scale; recurrence was summarized only after specimen-level inference.

#### Biological datasets: IPMN external comparison

The external comparison used three conventional 10x Visium sections spanning IPMN progression [55]: LG_1 (GSM7421780), HG_1 (GSM7421787), and PDAC_3 (GSM7421792). Published robust cell-type decomposition (RCTD) compositions [56] were mapped to the eleven major lineages used in the benchmark. All methods were restricted to the same 325 single-chain ligand–receptor pairs defined by the intersection of the benchmark databases. Because the spot pitch is approximately 100 *µ*m, the trusted HistoRange grid is 64–512 *µ*m.

The external comparison evaluates pathway-level concordance rather than HistoRange’s range or anisotropic-geometry claims. The scored panel follows the published benchmark and includes the methods that could be run reproducibly under the common input and interaction universe. Significant interaction genes were tested for Kyoto Encyclopedia of Genes and Genomes (KEGG) pathway enrichment [57]; predicted pathways were compared with the literature-supported reference set using precision, recall, and F1. The reported scores use the whole-KEGG-gene enrichment background; mean F1 is the unweighted mean across the three sections. Comparator status and exclusions are reported in Table C in S1 Appendix.

#### Biological datasets: colorectal and pancreatic tumors

The colorectal analysis used Visium HD specimen GSM8594568 at 32 *µ*m resolution. A serial Xenium section was used only for compartment-level consistency, not pointwise validation. The pancreatic analysis used a public Visium HD 3^*′*^ section at the same 32 *µ*m scale. Its specimen-wide family contained 436 eligible interactions, including 262 secreted and 174 contact-annotated pairs.

## Data, Materials, and Software Availability

Conventional Visium IPMN data are in GEO series GSE233254; the analyzed sections are GSM7421780 (LG_1), GSM7421787 (HG_1), and GSM7421792 (PDAC_3), with published cell-type annotations in GSE233293. Colorectal Visium HD data are in GSE280315 (GSM8594568), with the serial Xenium dataset in GSE280314. The lung adenocarcinoma dataset is the 10x Genomics `Visium_HD_Human_Lung_Cancer_HD_Only_A dataset`, and the pancreatic ductal adenocarcinoma dataset is the 10x Genomics `Visium_HD_3prime_Human_Pancreatic_Cancer` dataset. The four pretreatment *EGFR*-mutant NSCLC tumors are in GEO series GSE301973. All entire code is available at https://github.com/wangsresearchgroup/HistoRange.

## Supporting Information

**S1 Appendix. Supplementary methods, benchmark specifications, additional results, and tables**. This file contains detailed image-processing and numerical methods, simulation specifications, additional biological and numerical results, and Tables A–D.

## Notes

### Competing Interest Statement

The authors have declared no competing interest.

## References

1. Armingol E, Officer A, Harismendy O, Lewis NE. Deciphering cell-cell interactions and communication from gene expression. Nat Rev Genet. 2021;22(2):71–88. doi: 10.1038/s41576-020-00292-x.

2. Su J, Song Y, Zhu Z, Huang X, Fan J, Qiao J, et al. Cell–cell communication: new insights and clinical implications. Signal Transduct Target Ther. 2024;9:196. doi: 10.1038/s41392-024-01888-z.

3. Stylianopoulos T, Diop-Frimpong B, Munn LL, Jain RK. Diffusion anisotropy in collagen gels and tumors: the effect of fiber network orientation. Biophys J. 2010;99(10):3119–28. doi: 10.1016/j.bpj.2010.08.065.

4. Netti PA, Berk DA, Swartz MA, Grodzinsky AJ, Jain RK. Role of extracellular matrix assembly in interstitial transport in solid tumors. Cancer Res. 2000;60(9):2497–503.

5. Duchesne L, Octeau V, Bearon RN, Beckett A, Prior IA, Lounis B, et al. Transport of fibroblast growth factor 2 in the pericellular matrix is controlled by the spatial distribution of its binding sites in heparan sulfate. PLoS Biol. 2012;10(7):e1001361. doi: 10.1371/journal.pbio.1001361.

6. Schlissel G, Meziane M, Narducci D, Hansen AS, Li P. Diffusion barriers imposed by tissue topology shape Hedgehog morphogen gradients. Proc Natl Acad Sci U S A. 2024;121(36):e2400677121. doi: 10.1073/pnas.2400677121.

7. Cang Z, Nie Q. Inferring spatial and signaling relationships between cells from single cell transcriptomic data. Nat Commun. 2020;11(1):2084. doi: 10.1038/s41467-020-15968-5.

8. Shao X, Li C, Yang H, Lu X, Liao J, Qian J, et al. Knowledge-graph-based cell-cell communication inference for spatially resolved transcriptomic data with SpaTalk. Nat Commun. 2022;13(1):4429. doi: 10.1038/s41467-022-32111-8.

9. Cang Z, Zhao Y, Almet AA, Stabell A, Ramos R, Plikus MV, et al. Screening cell-cell communication in spatial transcriptomics via collective optimal transport. Nat Methods. 2023;20(2):218–28. doi: 10.1038/s41592-022-01728-4.

10. Li Z, Wang T, Liu P, Huang Y. SpatialDM for rapid identification of spatially co-expressed ligand-receptor and revealing cell-cell communication patterns. Nat Commun. 2023;14(1):3995. doi: 10.1038/s41467-023-39608-w.

11. Fischer DS, Schaar AC, Theis FJ. Modeling intercellular communication in tissues using spatial graphs of cells. Nat Biotechnol. 2023;41:332–6. doi: 10.1038/s41587-022-01467-z.

12. Zhu J, Wang Y, Chang WY, Malewska A, Napolitano F, Gahan JC, et al. Mapping cellular interactions from spatially resolved transcriptomics data. Nat Methods. 2024;21(10):1830–42. doi: 10.1038/s41592-024-02408-1.

13. Hong J, Desai K, Nguyen TD, Nazaret A, Levy N, Ergen C, et al. AMICI: Attention Mechanism Interpretation of Cell-cell Interactions. bioRxiv. 2025:2025.09.22.677860. Preprint. doi: 10.1101/2025.09.22.677860.

14. Yu J, Zhao J, Ren T, Sun D, Wu LY. Advancing spatial cellular communication inference with ligand diffusion and transport model. Commun Biol. 2026;9(1):133. doi: 10.1038/s42003-025-09413-w.

15. Pham D, Tan X, Balderson B, Xu J, Grice LF, Yoon S, et al. Robust mapping of spatiotemporal trajectories and cell–cell interactions in healthy and diseased tissues. Nat Commun. 2023;14(1):7739. doi: 10.1038/s41467-023-43120-6.

16. Li L, Wang T, Liang Z, Yu H, Ma S, Yu L, et al. FineST: contrastive learning integrates histology and spatial transcriptomics for nuclei-resolved ligand-receptor analysis. Nat Commun. 2026;17(1):4645. doi: 10.1038/s41467-026-70528-7.

17. Wang X, Tao C, Jiang Y, Jiang Y, Liu H, Jiang Z, et al. Histology-Aware Graph for Modeling Intercellular Communication in Spatial Transcriptomics. bioRxiv. 2026. Preprint. doi: 10.64898/2026.01.22.701166.

18. Liu Z, Sun D, Wang C. Evaluation of cell-cell interaction methods by integrating single-cell RNA sequencing data with spatial information. Genome Biol. 2022;23(1):218. doi: 10.1186/s13059-022-02783-y.

19. Liu J, Ma L, Ju F, Zhao C, Yu L. SpaCcLink: exploring downstream signaling regulations with graph attention network for systematic inference of spatial cell-cell communication. BMC Biol. 2025;23(1):44. doi: 10.1186/s12915-025-02141-x.

20. Su JE, Chen S, Mankala S, Zhou W, Liu T, Zhao Y, et al. WACCCN: Wavelet-Based Multiscale Anisotropy-Aware Cell-Cell Communication Inference and Niche Segmentation. In: Proceedings of the 2025 9th International Conference on Computational Biology and Bioinformatics. ACM; 2025. p. 93–100. doi: 10.1145/3789938.3789958.

21. Efremova M, Vento-Tormo M, Teichmann SA, Vento-Tormo R. CellPhoneDB: inferring cell-cell communication from combined expression of multi-subunit ligand-receptor complexes. Nat Protoc. 2020;15(4):1484–506. doi: 10.1038/s41596-020-0292-x.

22. Jin S, Guerrero-Juarez CF, Zhang L, Chang I, Ramos R, Kuan CH, et al. Inference and analysis of cell-cell communication using CellChat. Nat Commun. 2021;12(1):1088. doi: 10.1038/s41467-021-21246-9.

23. Browaeys R, Saelens W, Saeys Y. NicheNet: modeling intercellular communication by linking ligands to target genes. Nat Methods. 2020;17(2):159–62. doi: 10.1038/s41592-019-0667-5.

24. Mason K, Sathe A, Hess PR, Rong J, Wu CY, Furth E, et al. Niche-DE: niche-differential gene expression analysis in spatial transcriptomics data identifies context-dependent cell-cell interactions. Genome Biol. 2024;25(1):14. doi: 10.1186/s13059-023-03159-6.

25. Zohora FT, Paliwal D, Flores-Figueroa E, Li J, Gao T, Notta F, et al. CellNEST reveals cell-cell relay networks using attention mechanisms on spatial transcriptomics. Nat Methods. 2025;22(7):1505–19. doi: 10.1038/s41592-025-02721-3.

26. Li S, Wang R, Liu S, Li SC. Finding spatially variable ligand-receptor interactions with functional support from downstream genes. Nat Commun. 2025;16(1):7784. doi: 10.1038/s41467-025-62988-0.

27. Rao N, Kumar T, Kazemi D, Hou S, Khakpoor A, Eapen MM, et al. Charting spatial ligand-target activity using Renoir. Nat Commun. 2026;17(1):3983. doi: 10.1038/s41467-026-72388-7.

28. Liu J, Manabe H, Qian W, Orikasa S, Ghaemmaghami J, Wang Y, et al. CytoSignal detects locations and dynamics of ligand-receptor signaling at cellular resolution from spatial transcriptomic data. Nat Genet. 2026;58:1396–408. doi: 10.1038/s41588-026-02624-9.

29. Daher A, Trucu D, Eftimie R. Calibrating tissue level PDE models of ligand dynamics using single cell and spatial transcriptomics data. NPJ Syst Biol Appl. 2026;12(1):44. doi: 10.1038/s41540-026-00657-8.

30. Chen H, Wang X, Sun Y, Vanegas NDP, Rodriguez J, Ghobashi A, et al. SpaFlow depicts the dynamics of ligand-receptor interaction in spatial transcriptomics data. bioRxiv. 2026:2026.04.17.719264. Preprint. doi: 10.64898/2026.04.17.719264.

31. Liu J, Sun S, Chen Z, Lv Z, Jiang S, Li G, et al. SpaGRD deciphers signaling architectures in spatial transcriptomics using graph reaction-diffusion systems. bioRxiv. 2026:2026.06.28.735031. Preprint. doi: 10.64898/2026.06.28.735031.

32. Zhao W, Liang Z, Huang X, Huang Y, Yu L. Hist2Cell: Deciphering fine-grained cellular architectures from histology images. Cell Genom. 2026;6(3):101137. doi: 10.1016/j.xgen.2025.101137.

33. Hou N, Yu Y, Wu Z, Zhang Y, Wu J, Ying B, et al. SpatioCell: deep integration of histology and spatial transcriptomics for profiling the cellular microenvironment at single-cell level. Sci Bull (Beijing). 2026;71(13):3347–62. doi: 10.1016/j.scib.2026.06.006.

34. Zhou Q, Wang S, Jiang Y, Liu Y, Wanyan T, Chen K, et al. DeSpaST: deconvoluting spatial transcriptomics signals to cell-level resolution using histology images. Brief Bioinform. 2026;27(4):bbag415. doi: 10.1093/bib/bbag415.

35. Smit MJ, Schlecht-Louf G, Neves M, van den Bor J, Penela P, Siderius M, et al. The CXCL12/CXCR4/ACKR3 Axis in the Tumor Microenvironment: Signaling, Crosstalk, and Therapeutic Targeting. Annu Rev Pharmacol Toxicol. 2021;61:541–63. doi: 10.1146/annurev-pharmtox-010919-023340.

36. Bachelerie F, Graham GJ, Locati M, Mantovani A, Murphy PM, Nibbs R, et al. An atypical addition to the chemokine receptor nomenclature: IUPHAR Review 15. Br J Pharmacol. 2015;172(16):3945–9. doi: 10.1111/bph.13182.

37. Hughes CE, Nibbs RJB. A guide to chemokines and their receptors. FEBS J. 2018;285(16):2944–71. doi: 10.1111/febs.14466.

38. Hong W, Yang B, He Q, Wang J, Weng Q. New Insights of CCR7 Signaling in Dendritic Cell Migration and Inflammatory Diseases. Front Pharmacol. 2022;13:841687. doi: 10.3389/fphar.2022.841687.

39. Östman A. PDGF receptors in tumor stroma: Biological effects and associations with prognosis and response to treatment. Adv Drug Deliv Rev. 2017;121:117–23. doi: 10.1016/j.addr.2017.09.022.

40. Reigstad LJ, Varhaug JE, Lillehaug JR. Structural and functional specificities of PDGF-C and PDGF-D, the novel members of the platelet-derived growth factors family. FEBS J. 2005;272(22):5723–41. doi: 10.1111/j.1742-4658.2005.04989.x.

41. Reschke R, Enk AH, Hassel JC. Chemokines and Cytokines in Immunotherapy of Melanoma and Other Tumors: From Biomarkers to Therapeutic Targets. Int J Mol Sci. 2024;25(12):6532. doi: 10.3390/ijms25126532.

42. Gorroño Etxebarria I, Aguirre U, Sanchez S, González N, Escobar A, Zabalza I, et al. Wnt-11 as a Potential Prognostic Biomarker and Therapeutic Target in Colorectal Cancer. Cancers (Basel). 2019;11(7):908. doi: 10.3390/cancers11070908.

43. Wang F, Long J, Li L, Wu ZX, Da TT, Wang XQ, et al. Single-cell and spatial transcriptome analysis reveals the cellular heterogeneity of liver metastatic colorectal cancer. Sci Adv. 2023;9(24):eadf5464. doi: 10.1126/sciadv.adf5464.

44. Wesolowski AJ, Pillay AM, Vardaka P, Nasrallah R, Greaves R, Li H, et al. Tumor-derived antioxidants suppress immunity by depriving T cells of reactive oxygen species. Science. 2026;393(6815):1036–44. doi: 10.1126/science.adz8203.

45. Jin S, Plikus MV, Nie Q. CellChat for systematic analysis of cell–cell communication from single-cell transcriptomics. Nat Protoc. 2025;20(1):180–219. doi: 10.1038/s41596-024-01045-4.

46. Ruifrok AC, Johnston DA. Quantification of histochemical staining by color deconvolution. Anal Quant Cytol Histol. 2001;23(4):291–9.

47. Bigün J, Granlund GH, Wiklund J. Multidimensional Orientation Estimation with Applications to Texture Analysis and Optical Flow. IEEE Trans Pattern Anal Mach Intell. 1991;13(8):775–90. doi: 10.1109/34.85668.

48. Matérn B. Spatial Variation. vol. 36 of Lecture Notes in Statistics. 2nd ed. New York: Springer; 1986. doi: 10.1007/978-1-4615-7892-5.

49. Patterson HD, Thompson R. Recovery of inter-block information when block sizes are unequal. Biometrika. 1971;58(3):545–54. doi: 10.1093/biomet/58.3.545.

50. Datta A, Banerjee S, Finley AO, Gelfand AE. Hierarchical nearest-neighbor Gaussian process models for large geostatistical datasets. J Am Stat Assoc. 2016;111(514):800–12. doi: 10.1080/01621459.2015.1044091.

51. North BV, Curtis D, Sham PC. A Note on the Calculation of Empirical P Values from Monte Carlo Procedures. Am J Hum Genet. 2002;71(2):439–41. doi: 10.1086/341527.

52. Benjamini Y, Hochberg Y. Controlling the false discovery rate: a practical and powerful approach to multiple testing. J R Stat Soc Series B Methodol. 1995;57(1):289–300. doi: 10.1111/j.2517-6161.1995.tb02031.x.

53. Sobol’ IM. On the Distribution of Points in a Cube and the Approximate Evaluation of Integrals. USSR Comput Math Math Phys. 1967;7(4):86–112. doi: 10.1016/0041-5553(67)90144-9.

54. Owen AB. Monte Carlo Variance of Scrambled Net Quadrature. SIAM J Numer Anal. 1997;34(5):1884–910. doi: 10.1137/S0036142994277468.

55. Ku LT, Bernard V, Min J, Yuan Y, Koay EJ, Maitra A, et al. Benchmarking tools for deciphering cellular crosstalk in spatially-resolved transcriptomics. Genome Biol. 2026;27(1):163. doi: 10.1186/s13059-026-04063-5.

56. Cable DM, Murray E, Zou LS, Goeva A, Macosko EZ, Chen F, et al. Robust Decomposition of Cell Type Mixtures in Spatial Transcriptomics. Nat Biotechnol. 2022;40:517–26. doi: 10.1038/s41587-021-00830-w.

57. Kanehisa M, Goto S. KEGG: Kyoto Encyclopedia of Genes and Genomes. Nucleic Acids Res. 2000;28(1):27–30. doi: 10.1093/nar/28.1.27.

